# PERK-dependent translational attenuation restrains a ubiquitin-dependent SQSTM1 phosphorylation program that supports tumor stress fitness

**DOI:** 10.64898/2026.12.06.771663

**Authors:** Ilinca-Maria Igescu, Shatha Boukeileh, Asala Sabbah, Sara Mahajna, Raghad Barhoum, Rana Badawia, Santosh Kumar-Maurya, Mohamed Mahameed

**Affiliations:** School of Pharmacy, The Hebrew University of Jerusalem, Ein Kerem Campus, Jerusalem 91120, Israel

## Abstract

Tumor cells rely on the unfolded protein response to survive proteotoxic stress, but how this response shapes selective autophagy is poorly understood. SQSTM1/p62, a ubiquitin-binding autophagy receptor and signaling scaffold, is regulated by phosphorylation, yet whether endoplasmic reticulum (ER) stress controls this regulation remains unclear. Here we show that PERK acts as a brake on stress-induced SQSTM1 phosphorylation. Across mechanistically distinct ER stressors, including the HIV protease inhibitor nelfinavir, PERK inhibition unmasked a reversible, multisite phosphorylation response that was strongest at Ser349 and Ser403; genetic loss of PERK, but not of IRE1α or ATF6, phenocopied this effect at Ser349. The response was independent of NRF2 and ATF4, was controlled by eIF2α signaling, depended on ongoing protein synthesis and UBA1-dependent ubiquitin conjugation, and was enhanced by proteasome or p97 inhibition. SQSTM1 complexes contained BiP and ER-luminal TurboID-labeled proteins, consistent with a contribution from ER-derived ubiquitinated substrates. Across six cancer cell lines, PERK inhibition increased protein synthesis, ubiquitin conjugates and SQSTM1 phosphorylation together in the same four lines and in none of the others. In HepG2 hepatocellular carcinoma cells, combined S349D/S403D phosphomimetic substitutions conferred the greatest growth advantage under low-serum conditions and produced the largest NSG xenograft tumors, whereas growth in nutrient-replete medium differed only modestly. These findings identify PERK-controlled translation as a gate on SQSTM1 signaling and link a Ser349/Ser403 phosphorylation state to tumor-cell fitness under stress.

## Introduction

Tumor cells must adapt to persistent and fluctuating stresses, including increased protein synthesis, nutrient limitation, hypoxia, and oxidative damage.^1,2^ These conditions can disrupt endoplasmic reticulum (ER) proteostasis and activate the unfolded protein response (UPR), a network that adjusts protein synthesis and expands the cell’s capacity to fold or degrade proteins.^3,4^ In mammalian cells, the UPR is initiated by three ER stress transducers: PERK, IRE1α, and ATF6.^3,4^ These ER-resident transducers are activated by the accumulation of misfolded proteins in the ER lumen and initiate signaling to restore ER homeostasis. PERK phosphorylates its canonical downstream target, eIF2α, transiently attenuating global translation while promoting the selective translation of stress-protective transcription factors, particularly ATF4.^5,6^ IRE1α has endoribonuclease activity and splices XBP1 mRNA to generate a transcript encoding a functional transcription factor.^7^ Upon ER stress, ATF6 translocates to the Golgi, where it is cleaved to release an active transcription factor.^8^ Together, these pathways promote the restoration of ER homeostasis and support cell survival by upregulating chaperones and components of the ER folding machinery while simultaneously attenuating protein synthesis, thereby reducing the protein-folding burden. While the UPR aims to restore ER homeostasis, unresolved or prolonged ER stress can activate signaling pathways that promote cell death.^9^ The UPR therefore provides a key point of adaptation for tumor cells facing proteotoxic stress.^1,2^

SQSTM1 (also called p62) is a selective autophagy receptor and signaling scaffold that links ubiquitinated proteins to autophagic degradation.^10^ Its ubiquitin-associated (UBA) domain binds ubiquitinated cargo, its LC3-interacting region (LIR) delivers cargo to autophagosomes, and its KEAP1-interacting region (KIR) lets it modulate KEAP1–NRF2 signaling.^11–14^ Phosphorylation tunes these activities site by site. In human SQSTM1, phosphorylation of Ser349 within the KIR enhances KEAP1 binding, stabilizing NRF2 and driving antioxidant gene expression, whereas phosphorylation of Ser403 and Ser407 within the UBA domain increases binding to ubiquitinated cargo and supports selective degradation.^15–19^ Phosphorylation therefore couples stress signaling to protein quality control, although its effects depend on cellular and stress context.

SQSTM1 has context-dependent roles in cancer.^20,21^ Selective autophagy limits the accumulation of damaged proteins and organelles, yet SQSTM1 accumulation in some tumors promotes stress adaptation through oncogenic signaling. Ser349-phosphorylated SQSTM1 has been linked to NRF2-dependent metabolic reprogramming and drug tolerance in hepatocellular carcinoma,^22,23^ and SQSTM1 accumulation promotes neoplastic progression in pancreatic cancer models.^24^ What remains unknown is how ER stress, a common feature of the tumor microenvironment, regulates SQSTM1 phosphorylation.

ER stress is known to raise SQSTM1 mRNA, mainly through NRF2,^13,25^ but its effects on phosphorylation at distinct sites, the underlying mechanism, the variation between cell types and the contribution of individual phosphorylation events to tumor-cell adaptation have not been defined.

Here we show that PERK is a brake on SQSTM1 phosphorylation. When ER stress was combined with PERK inhibition, SQSTM1 was phosphorylated at multiple sites, most strongly at Ser349 and Ser403, independently of IRE1α and ATF6 and without a requirement for NRF2. The response was controlled by eIF2α signaling, tracked with restored protein synthesis and depended on ubiquitin conjugation, with proteomic and proximity-labeling data implicating ER-derived proteins in SQSTM1 complexes. Across six cancer cell lines, the response appeared where PERK inhibition restored protein synthesis and increased ubiquitin conjugates. Finally, in HepG2 hepatocellular carcinoma cells, phosphomimetic substitutions at Ser349 and Ser403 enhanced growth under nutrient limitation and supported xenograft tumor growth in NSG mice.

## Results

### PERK restrains a reversible, multisite SQSTM1 phosphorylation program triggered by diverse ER insults

SQSTM1 function depends not only on its abundance but on site-specific phosphorylation that tunes cargo recognition and signaling. We therefore asked whether PERK, a principal ER stress sensor, shapes the SQSTM1 phosphorylation state.

We treated Mel-526 melanoma cells for 16 h with the ER-stress inducer thapsigargin (Tg),^26^ the PERK inhibitor GSK2606414 (PERKi),^27^ or both, and profiled SQSTM1 phosphorylation at several regulatory sites (Fig. 1a). Tg or PERKi alone induced only limited phosphorylation, but their combination triggered a striking multisite response (lanes 2 and 3 vs 4). Ser349 showed the strongest induction, followed by Ser403, with increased phosphorylation also at Thr269/Ser272 and Ser366 (Fig. 1b). Total SQSTM1 abundance did not increase. Tg reduced viability, but adding PERKi caused no further significant loss (Fig. 1c), so the phosphorylation response is unlikely to reflect differences in cell viability. PERK inhibition thus unmasks a potent post-translational response of SQSTM1 to ER stress.

**Figure 1.**
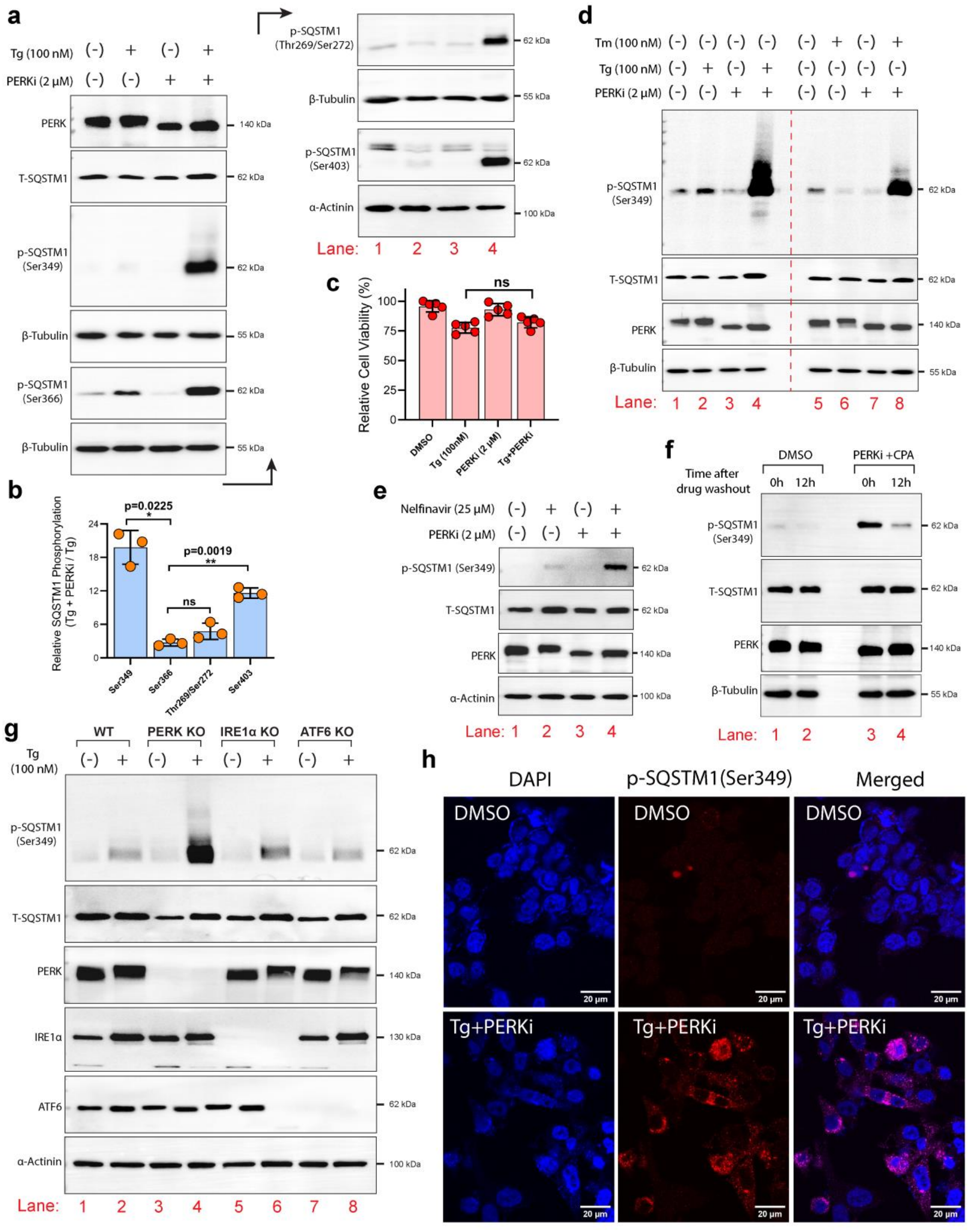
PERK suppresses a reversible, multisite SQSTM1 phosphorylation response to diverse ER insults. **(a)** Western blot analysis of the indicated proteins in WT Mel-526 cells treated for 16 h with DMSO, thapsigargin (Tg; 100 nM), the PERK inhibitor GSK2606414 (PERKi; 2 μM), or Tg plus PERKi. β-Tubulin and α-actinin served as loading controls. **(b)** Densitometric analysis of the indicated SQSTM1 phosphorylation sites. Values show the fold change in Tg-plus-PERKi-treated cells relative to Tg-treated cells, after normalization to the corresponding loading control. Differences among phosphosite fold changes were assessed using Welch’s one-way ANOVA, followed by Dunnett’s T3 multiple-comparison test to compare each site with Ser366, which showed the lowest phosphorylation level. *n* = 3; adjusted *P* values are reported. **(c)** Relative viability of WT Mel-526 cells treated for 16 h with DMSO, Tg (100 nM), PERKi (2 μM), or Tg plus PERKi. Bars show mean ± SD; dots represent individual biological replicates (n = 5). The Tg and Tg-plus-PERKi groups were compared using a two-tailed paired *t*-test, with each parallel experiment treated as a matched pair. **(d)** Western blot analysis of the indicated proteins in WT Mel-526 cells treated for 16 h with the indicated compounds. Lanes 1–4 show DMSO, Tm (100 nM), PERKi (2 μM), or Tm plus PERKi; lanes 5–8 show DMSO, Tg (100 nM), PERKi, or Tg plus PERKi. The dashed line separates the Tm and Tg treatment groups. **(e)** Western blot analysis of the indicated proteins in WT Mel-526 cells treated for 16 h with DMSO, nelfinavir (25 μM), PERKi (2 μM), or nelfinavir plus PERKi. **(f)** Mel-526 cells were treated with DMSO or CPA (25 µM) plus PERKi for 16 h. The compounds were then removed, and cells were collected immediately after washout (0 h) or after a 12-h recovery period. Lysates were analyzed for SQSTM1 phosphorylated at Ser349, total SQSTM1, PERK, and β-tubulin. **(g)** WT, PERK-knockout, IRE1α-knockout, and ATF6-knockout Mel-526 cells were treated for 16 h with DMSO or Tg (100 nM). SQSTM1 Ser349 phosphorylation and total SQSTM1 abundance were assessed by immunoblotting. Immunoblots for PERK, IRE1α, and ATF6 confirmed loss of the corresponding proteins; α-actinin served as a loading control. **(h)** Representative immunofluorescence images of Mel-526 cells treated with DMSO or Tg plus PERKi and stained for SQSTM1 phosphorylated at Ser349 (red) and DNA (DAPI; blue). Scale bars, 20 μm. Immunoblots and images are representative of three independent experiments. Source data are provided in the Source Data file.

The response was not specific to the disruption of ER calcium homeostasis by Tg. With tunicamycin (Tm), which causes ER stress by inhibiting N-linked glycosylation, PERKi again produced a dramatic accumulation of Ser349-phosphorylated SQSTM1 that neither treatment achieved alone (Fig. 1d, lane 2 vs 4 and 6 vs 8). PERK suppression therefore potentiates SQSTM1 phosphorylation in response to mechanistically distinct ER insults.

The response was also elicited by a clinically approved drug. Nelfinavir, an HIV protease inhibitor that perturbs ER proteostasis,^28^ caused only weak Ser349 phosphorylation on its own, but combined with PERKi it markedly increased phosphorylation without substantially changing total SQSTM1 (Fig. 1e, lane 2 vs 4). PERK suppression therefore potentiates SQSTM1 phosphorylation across pharmacologically and mechanistically distinct ER insults, including one used in the clinic.

The phosphorylation state was reversible. We replaced Tg, which inhibits SERCA irreversibly, with the reversible SERCA inhibitor cyclopiazonic acid (CPA).^29^ Mel-526 cells treated with CPA and PERKi for 16 h showed strongly elevated Ser349 phosphorylation, which fell markedly during a 12-h recovery after drug washout while total SQSTM1 remained largely unchanged (Fig. 1f, lane 3 and 4). The response is therefore dynamic rather than a fixed accumulation in damaged or terminally stressed cells.

Genetic loss of PERK reproduced the effect, arguing against an off-target action of GSK2606414^30^ and establishing specificity among UPR sensors. We generated PERK-, IRE1α- and ATF6-deficient Mel-526 cells and exposed them to Tg alone. Tg induced substantially greater Ser349 phosphorylation in PERK-deficient cells than in wild-type, IRE1α-deficient or ATF6-deficient cells (Fig. 1g, lane 4 vs 2, 6 and 8). PERK is thus the UPR sensor that restrains SQSTM1 Ser349 phosphorylation during ER stress.

Immunofluorescence further showed that PERK suppression reshapes where phosphorylated SQSTM1 resides. DMSO-treated cells displayed a weak, diffuse phospho-Ser349 signal, whereas Tg plus PERKi produced prominent phospho-Ser349-positive puncta and clusters enriched in the perinuclear region^14^ (Fig. 1h). PERK suppression thus converts ER stress into a spatially organized SQSTM1 phosphorylation response rather than a uniform cytoplasmic increase.

Together, these data identify PERK as a previously unrecognized brake on stress-induced SQSTM1 phosphorylation. Across distinct ER insults, pharmacological or genetic PERK suppression unmasks a robust, reversible and spatially organized phosphorylation program dominated by Ser349. We next asked how PERK exerts this control.

### PERK restrains stress-induced SQSTM1 phosphorylation through eIF2α, independently of NRF2 and ATF4

Because NRF2 can induce SQSTM1 transcription^13^ and PERK signaling has been linked to NRF2 activation,^31^ we first tested whether NRF2 mediates the response. Tg plus PERKi induced robust and comparable Ser349 phosphorylation in wild-type and NRF2-knockout Mel-526 cells, with total SQSTM1 largely unchanged (Fig. 2a, lane 4 vs. lane 9). Bortezomib (BTZ), which stabilizes NRF2 by blocking its proteasomal degradation, served as a positive control and confirmed NRF2 loss in the knockout cells (lane 5 vs. lane 10). NRF2 is therefore dispensable for the response.

**Figure 2.**
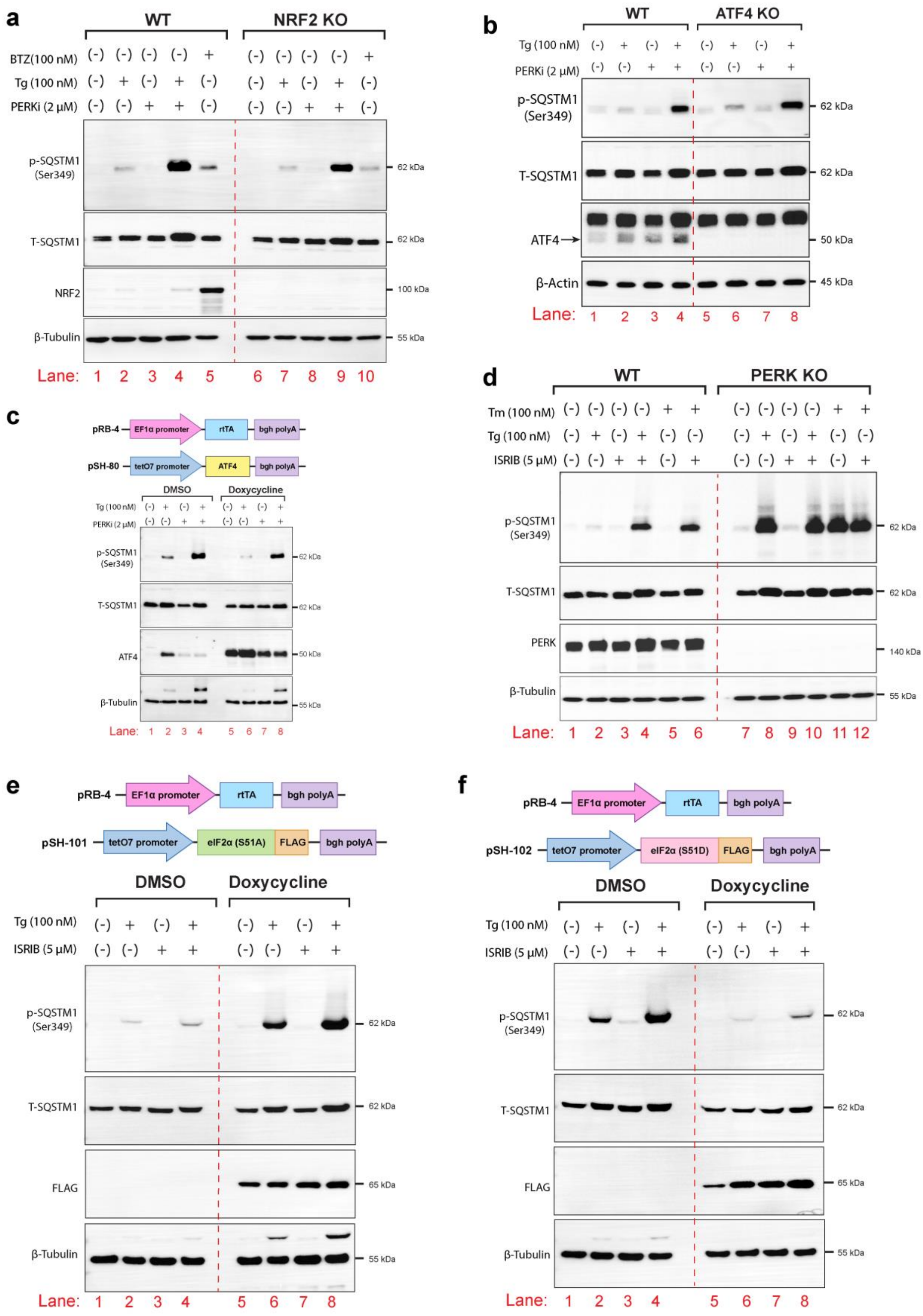
PERK–eIF2α signaling restrains stress-induced SQSTM1 Ser349 phosphorylation independently of NRF2 and ATF4. **(a)** Western blot analysis of the indicated proteins in WT and NRF2-knockout Mel-526 cells treated for 16 h with DMSO, Tg (100 nM), PERKi (2 μM), Tg plus PERKi, or bortezomib (BTZ; 100 nM). **(b)** Western blot analysis of the indicated proteins in WT and ATF4-knockout Mel-526 cells treated for 16 h with DMSO, Tg (100 nM), PERKi (2 μM), or Tg plus PERKi. **(c)** (Top) Schematics of the expression cassettes used to generate a stable Mel-526 cell line with doxycycline-inducible ATF4 expression. (Bottom) Immunoblot analysis of the inducible ATF4-expressing cells treated for 16 h with DMSO, Tg (100 nM), PERKi (2 μM), or Tg plus PERKi, in the presence or absence of doxycycline (2 μg/mL), as indicated. **(d)** Western blot analysis of the indicated proteins in WT and PERK-knockout Mel-526 cells treated for 16 h with DMSO, Tg (100 nM), or Tm (100 nM), with or without ISRIB (5 μM). **(e,f)** (Top) Schematics of the expression cassettes used to generate stable cell lines expressing doxycycline-inducible Flag-tagged eIF2α-S51A (e) or eIF2α-S51D (f). (Bottom) Immunoblot analysis of the corresponding cell lines treated for 16 h with DMSO, Tg (100 nM), ISRIB (5 μM), or Tg plus ISRIB, in the presence or absence of doxycycline (2 μg/mL), as indicated. β-Tubulin or β-actin served as loading controls, as indicated. Blots are representative of three independent experiments. Source data are provided in the Source Data file.

ATF4, whose translation is preferentially induced during ER stress, is a major effector of PERK signaling, so we tested it next. Tg plus PERKi induced similar Ser349 phosphorylation in wild-type and ATF4-knockout cells (Fig. 2b, lane 4 vs. lane 8), and doxycycline-induced ATF4 expression did not substantially alter the response (Fig. 2c, lane 4 vs. lane 8). ATF4 is therefore also dispensable under these conditions.

PERK also phosphorylates eIF2α, which suppresses global cap-dependent translation initiation while permitting translation of selected integrated stress response (ISR) mRNAs. To test whether this arm restrains SQSTM1 phosphorylation, we used ISRIB, which stabilizes active eIF2B and counteracts the translational effects of eIF2α phosphorylation without preventing the phosphorylation itself.^32–34^ In wild-type cells, ISRIB increased Ser349 phosphorylation during Tg- or Tm-induced ER stress (Fig. 2d, lane 2 vs. lane 4 and lane 5 vs. lane 6). PERK-knockout cells already showed pronounced phosphorylation after Tg or Tm alone (lanes 8 and 11), and ISRIB added little (lane 8 vs. lane 10 and lane 11 vs. lane 12). This is consistent with PERK loss and ISRIB acting through a shared eIF2α-regulated pathway, although a ceiling effect cannot be excluded.

Genetic manipulation of eIF2α Ser51 pointed the same way. We generated Mel-526 cells carrying doxycycline-inducible eIF2α S51A, a non-phosphorylatable variant, or eIF2α S51D, an aspartate substitution designed to mimic phosphorylation. Induction of S51A increased Tg-induced Ser349 phosphorylation (Fig. 2e, lane 2 vs. lane 6), and ISRIB increased it further (lane 6 vs. lane 8). Conversely, induction of S51D reduced Tg-induced phosphorylation with or without ISRIB (Fig. 2f, lane 2 vs. lane 6 and lane 4 vs. lane 8). Total SQSTM1 abundance was not substantially altered. Together, these results show that PERK–eIF2α-regulated translation restrains stress-induced SQSTM1 Ser349 phosphorylation, independently of NRF2 and ATF4, and raise the question of whether translation itself is the relevant variable.

### SQSTM1 Ser349 phosphorylation tracks with, and depends on, restored protein synthesis

Because neither NRF2 nor ATF4 was required, we asked whether the response reflects protein synthesis itself, which PERK–eIF2α signaling attenuates during ER stress.

We measured nascent protein synthesis by puromycin incorporation (SUnSET)^35^ in Mel-526 cells treated with DMSO, Tg, PERKi or Tg plus PERKi for the indicated durations (Fig. 3a,b). Tg reduced puromycin incorporation, whereas Tg plus PERKi raised incorporation above DMSO levels at later time points. This rise coincided with elevated Ser349 phosphorylation while total SQSTM1 remained comparatively stable, revealing a temporal association between restored translation and SQSTM1 phosphorylation.

**Fig. 3.**
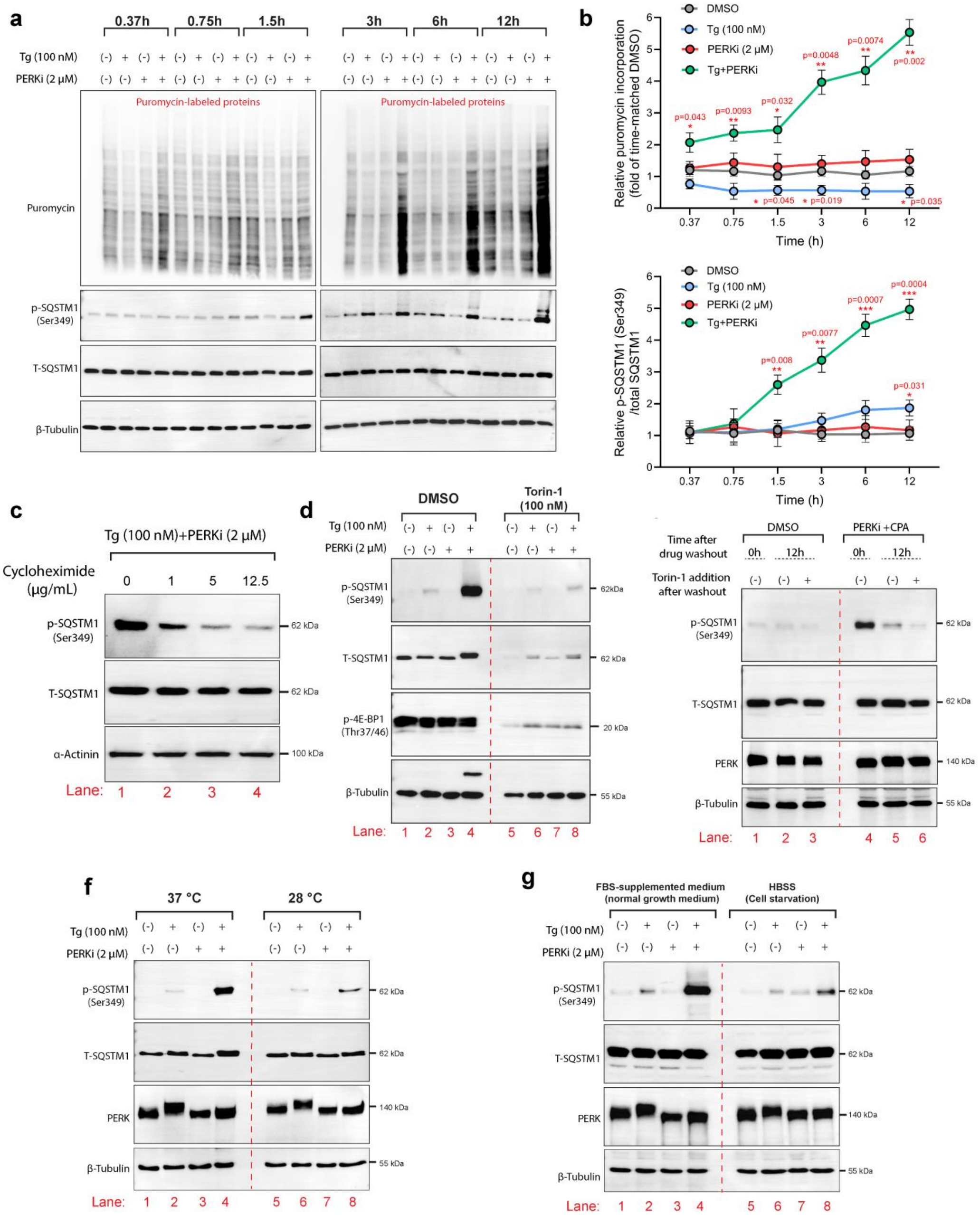
Increased translational activity contributes to stress-induced SQSTM1 Ser349 phosphorylation following PERK inhibition. **(a)** WT Mel-526 cells were treated with DMSO, Tg (100 nM), PERKi (2 μM), or Tg plus PERKi for the indicated durations. Immediately before collection, cells were pulse-labeled with puromycin (2 μg/mL) for 10 min at 37 °C, harvested, and stored at −80 °C until analysis. Lysates were analyzed by immunoblotting for puromycin incorporation, total SQSTM1, and SQSTM1 phosphorylated at Ser349 (p-SQSTM1 Ser349). β-Tubulin served as a loading control. **(b)** Densitometric quantification of puromycin incorporation (top; normalized to DMSO) and p-SQSTM1 Ser349 (bottom; normalized to total SQSTM1) in the samples shown in (a). Statistical significance was assessed using two-way ANOVA, followed by Dunnett’s multiple-comparisons test to compare each treatment with DMSO at each time point. Adjusted *P* values are reported; *n* = 3. **(c)** Immunoblot analysis of Mel-526 cells treated for 16 h with Tg (100 nM) plus PERKi (2 μM) in the presence of increasing concentrations of cycloheximide (CHX; 0, 1, 5, and 12.5 μg/mL), as indicated. **(d)** Immunoblot analysis of WT Mel-526 cells treated for 16 h with DMSO, Tg (100 nM), PERKi (2 μM), or Tg plus PERKi, with or without Torin-1 (100 nM). **(e)** Immunoblot analysis of Mel-526 cells treated for 16 h with DMSO or CPA (25 µM) plus PERKi. Cells were then washed and incubated in fresh medium with or without Torin-1 (100 nM). Samples were collected immediately after washout (0 h) or after a 12-h recovery period. **(f)** Immunoblot analysis of WT Mel-526 cells treated for 16 h with DMSO, Tg (100 nM), PERKi (2 μM), or Tg plus PERKi at 37 °C or 28 °C. **(g)** Immunoblot analysis of WT Mel-526 cells treated for 16 h with DMSO, Tg (100 nM), PERKi (2 μM), or Tg plus PERKi in FBS-supplemented growth medium or Hanks’ balanced salt solution (HBSS). Blots are representative of three independent experiments. Source data are provided in the Source Data file.

Blocking translation elongation with cycloheximide (CHX) attenuated Ser349 phosphorylation in a dose-dependent manner in Tg plus PERKi-treated cells, without a comparable reduction in total SQSTM1 (Fig. 3c). Ongoing protein synthesis therefore contributes to the full response.

Torin-1, an mTOR inhibitor,^36^ reduced 4E-BP1 phosphorylation, confirming mTORC1 inhibition, and markedly reduced Tg plus PERKi-induced Ser349 phosphorylation (Fig. 3d, lane 4 vs 8). Because Torin-1 also lowered total SQSTM1 and mTORC1 has itself been implicated in Ser349 phosphorylation^16^, this experiment cannot separate reduced protein synthesis, reduced SQSTM1 abundance and loss of mTORC1-dependent phosphorylation.

Ser349 phosphorylation remained mTOR-sensitive during recovery. After 16 h of CPA plus PERKi, followed by washout and 12 h of recovery with or without Torin-1 (Fig. 3e), phosphorylation declined (lane 4 vs 5) and fell further with Torin-1 (lane 5 vs 6), while total SQSTM1 remained comparatively unchanged. This is consistent with an mTOR-sensitive contribution to the persistence of the phosphorylated state.

Two further conditions that dampen biosynthetic activity also weakened the response. Lowering the incubation temperature from 37 °C to 28 °C markedly attenuated Tg/PERKi-induced Ser349 phosphorylation while total SQSTM1 remained largely unchanged (Fig. 3f, lane 4 vs 8), and nutrient withdrawal in Hanks’ balanced salt solution (HBSS) reduced phosphorylation relative to complete medium (Fig. 3g, lane 4 vs 8). Both manipulations have pleiotropic effects, but together they indicate that the response is sensitive to the cell’s metabolic and biosynthetic state.

Together, these results associate the release of PERK-dependent translational attenuation with SQSTM1 phosphorylation. The response also depended on mTOR activity, temperature and nutrients. Whether ongoing translation acts by increasing proteotoxic burden, by producing a required regulator, or both, remained open, so we turned to the proteins associated with SQSTM1.

### SQSTM1 phosphorylation depends on ubiquitin conjugation and links to ER proteostasis

To identify proteins that associate with SQSTM1 during ER stress and PERK inhibition, we immunoprecipitated total SQSTM1 from Mel-526 cells treated for 16 h with DMSO, Tg, PERKi or Tg plus PERKi, using an SQSTM1-specific antibody and protein A agarose beads, and identified co-recovered proteins by quantitative mass spectrometry.

Tg increased recovery of the ER-resident chaperone HSPA5/BiP in SQSTM1 immunoprecipitates relative to DMSO (Fig. 4a), whereas PERKi alone changed the associated proteome comparatively little (Fig. 4b). Tg plus PERKi increased recovery of BiP and of ubiquitin-derived peptides assigned to UBC, UBB, RPS27A and UBA52 (Fig. 4c). Because these gene products share ubiquitin sequences, we interpret this as enrichment of ubiquitin rather than recruitment of four distinct proteins.

**Fig. 4.**
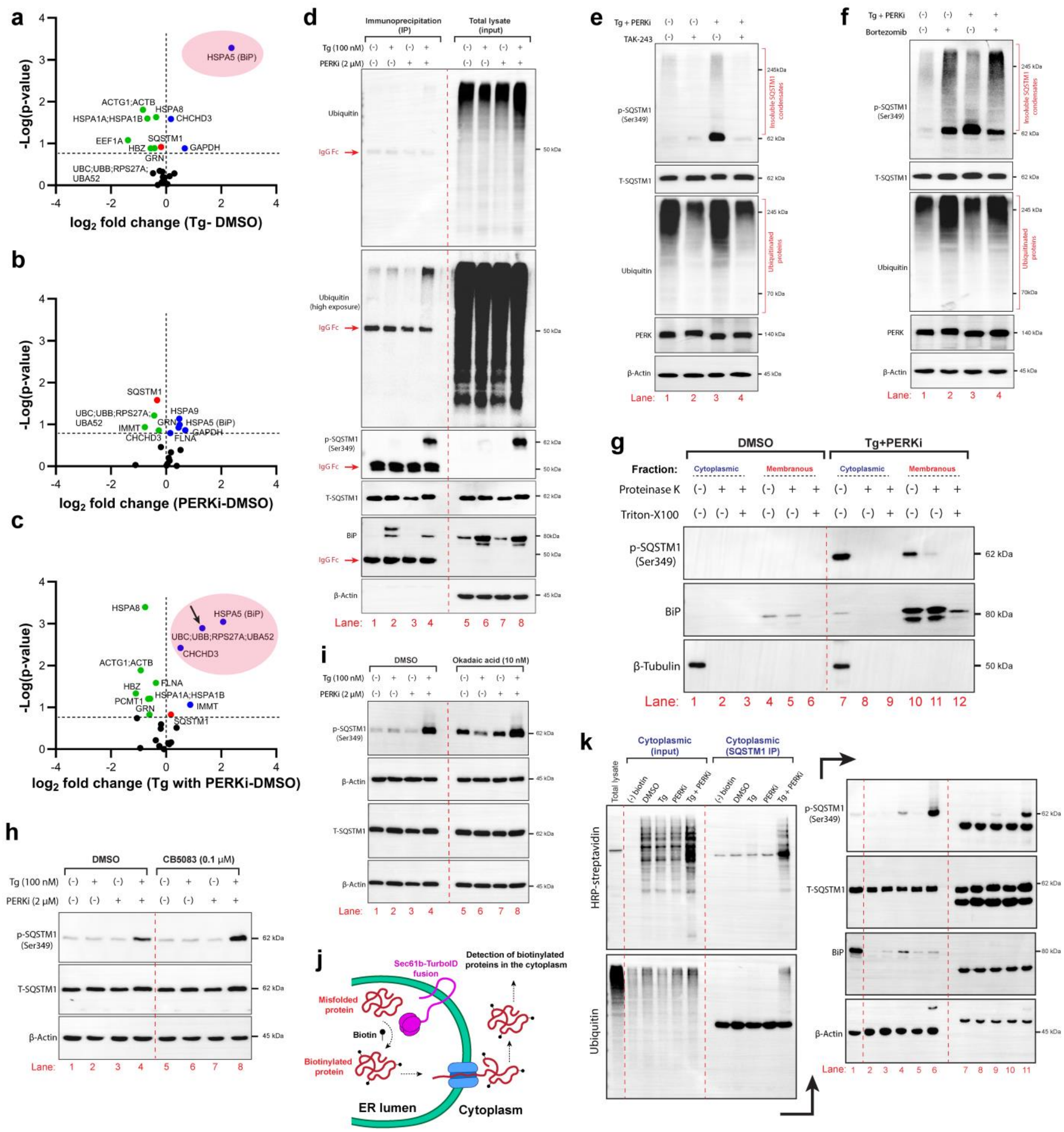
Ubiquitin-dependent proteostasis contributes to stress-induced SQSTM1 Ser349 phosphorylation. Volcano plots show log₂ fold change in protein abundance versus −log₁₀ (raw *P* value) for Tg-treated cells **(a)**, PERKi-treated cells **(b)**, and Tg-plus-PERKi-treated cells **(c)**, each compared with DMSO-treated cells (*n* = 3 independent biological replicates per condition). Significance was determined using an FDR-adjusted value below 0.05. **(d)** Immunoblot analysis of whole-cell lysates and SQSTM1 immunoprecipitates from WT Mel-526 cells treated for 16 h with DMSO, Tg (100 nM), PERKi (2 μM), or Tg plus PERKi. **(e,f)** Immunoblot analysis of the indicated proteins in WT Mel-526 cells treated for 16 h with DMSO or Tg plus PERKi in the presence or absence of TAK-243 (100 nM; **e**) or bortezomib (BTZ; 100 nM; **f**). **(g)** Mel-526 cells were treated for 16 h with DMSO or Tg plus PERKi. Lysates were fractionated into cytosolic and membrane fractions, treated with proteinase K with or without Triton X-100 as indicated, and analyzed by immunoblotting. **(h,i)** Immunoblot analysis of the indicated proteins in WT Mel-526 cells treated for 16 h with DMSO, Tg (100 nM), PERKi (2 μM), or Tg plus PERKi in the presence of CB-5083 (0.1 μM; **h**) or okadaic acid (10 nM; **i**). **(j)** Schematic of ER-luminal protein biotinylation using Sec61β–TurboID and analysis of cytosolic fractions. **(k)** Cytosolic fractions from WT Mel-526 cells expressing Sec61β–TurboID, treated as indicated with biotin, were analyzed directly (input) or following SQSTM1 immunoprecipitation. Blots were probed for biotinylated proteins by HRP-streptavidin and for ubiquitin, SQSTM1 phosphorylated at Ser349, total SQSTM1, BiP, and β-actin. Blots are representative of three independent experiments. Source data are provided in the Source Data file.

Immunoblotting of SQSTM1 immunoprecipitates and input lysates confirmed these associations (Fig. 4d). Tg plus PERKi increased the Ser349-phosphorylated SQSTM1 signal within the recovered SQSTM1 pool together with ubiquitin-reactive material, and BiP was detected in SQSTM1 immunoprecipitates after Tg, alone or combined with PERKi. Because the immunoprecipitation captured total SQSTM1, these data do not show that BiP or ubiquitin bind preferentially to phosphorylated SQSTM1, or that they interact with it directly.

The coincidence of restored translation, ubiquitin enrichment and SQSTM1 phosphorylation suggested that continued protein synthesis during unresolved ER stress increases the load on ubiquitin-dependent protein quality control. If so, blocking ubiquitin conjugation should suppress the response. The UBA1 inhibitor TAK-243^37^ markedly suppressed Tg/PERKi-induced Ser349 phosphorylation without a comparable reduction in total SQSTM1 (Fig. 4e), indicating that the full response depends on UBA1-dependent ubiquitin conjugation.

The complementary prediction is that impaired degradation of ubiquitinated proteins should promote phosphorylation. Proteasome inhibition with bortezomib increased ubiquitin-reactive material and induced Ser349 phosphorylation in the absence of Tg/PERKi (Fig. 4f), and it also increased high-molecular-weight species detected by the phospho-SQSTM1 antibody. The identity of these species is unresolved, and their detection alone does not show incorporation of phosphorylated SQSTM1 into higher-order assemblies. The opposing effects of UBA1 inhibition and proteasome blockade nonetheless tie SQSTM1 Ser349 phosphorylation to ubiquitin-dependent proteostasis.

The recovery of BiP in SQSTM1 immunoprecipitates prompted us to examine the distribution and membrane accessibility of both proteins. We separated DMSO- and Tg plus PERKi-treated cells into cytosolic and membrane-containing fractions and treated them with proteinase K with or without Triton X-100 (Fig. 4g). β-Tubulin was recovered in the cytosolic fraction and was protease-sensitive, supporting the fractionation procedure. BiP was recovered mainly in the membrane-containing fraction and remained protected from proteinase K until detergent permeabilization, consistent with a membrane-enclosed compartment.

After Tg/PERKi treatment, Ser349-phosphorylated SQSTM1 appeared in both cytosolic and membrane-containing fractions, and in both the signal was largely lost after proteinase K without detergent. Most phospho-SQSTM1 was therefore protease-accessible, consistent with a cytosolic or cytosol-exposed membrane-associated population rather than a luminal one. The fractionation does not identify the organelle involved.

Impairing p97-dependent substrate processing, which includes substrate extraction during ER-associated degradation (ERAD),^38^ enhanced the response: the p97 inhibitor CB-5083^39^ increased the Ser349-phosphorylated SQSTM1 signal under Tg plus PERKi, while total SQSTM1 remained comparatively stable (Fig. 4h). Because p97 also serves other proteostasis pathways, this result does not by itself establish an ERAD-specific mechanism or an ER origin for the SQSTM1-associated ubiquitinated substrates.

The serine/threonine phosphatase inhibitor okadaic acid increased basal Ser349 phosphorylation but had a comparatively modest additional effect under Tg plus PERKi (Fig. 4i). Phosphatase-sensitive processes thus influence basal Ser349 phosphorylation, but these data neither exclude a role in the stress-induced response nor identify a phosphatase acting directly on SQSTM1.

Together, these data pointed to ER-derived proteins as contributors to the response. To test this directly, we generated Mel-526 cells stably expressing Sec61β–TurboID,^40,41^ which places TurboID on the ER-luminal side of the membrane and biotinylates proteins in the ER lumen. We treated cells with DMSO, Tg, PERKi or Tg plus PERKi in the presence of biotin for 16 h, isolated cytosolic fractions, and analyzed them directly or after SQSTM1 immunoprecipitation (Fig. 4j,k), with total-cell lysate and cells treated without biotin as controls. Tg plus PERKi was associated with increased biotinylated and ubiquitinated proteins in SQSTM1 immunoprecipitates, supporting the involvement of ER-derived proteins in the response.

### Cell-line-specific translational recovery tracks with ubiquitin accumulation and SQSTM1 phosphorylation

To test whether the response is conserved across cancer types, we examined six cell lines of distinct tissue origin: Mel-526 and A375 melanoma, A549 lung adenocarcinoma, MCF-7 breast cancer, HCT-116 colorectal cancer and HepG2 hepatocellular carcinoma cells. We treated cells for 16 h with DMSO, Tg, PERKi or Tg plus PERKi and immunoblotted for Ser349-phosphorylated SQSTM1, total SQSTM1, PERK and ubiquitin conjugates (Fig. 5a).

**Fig. 5.**
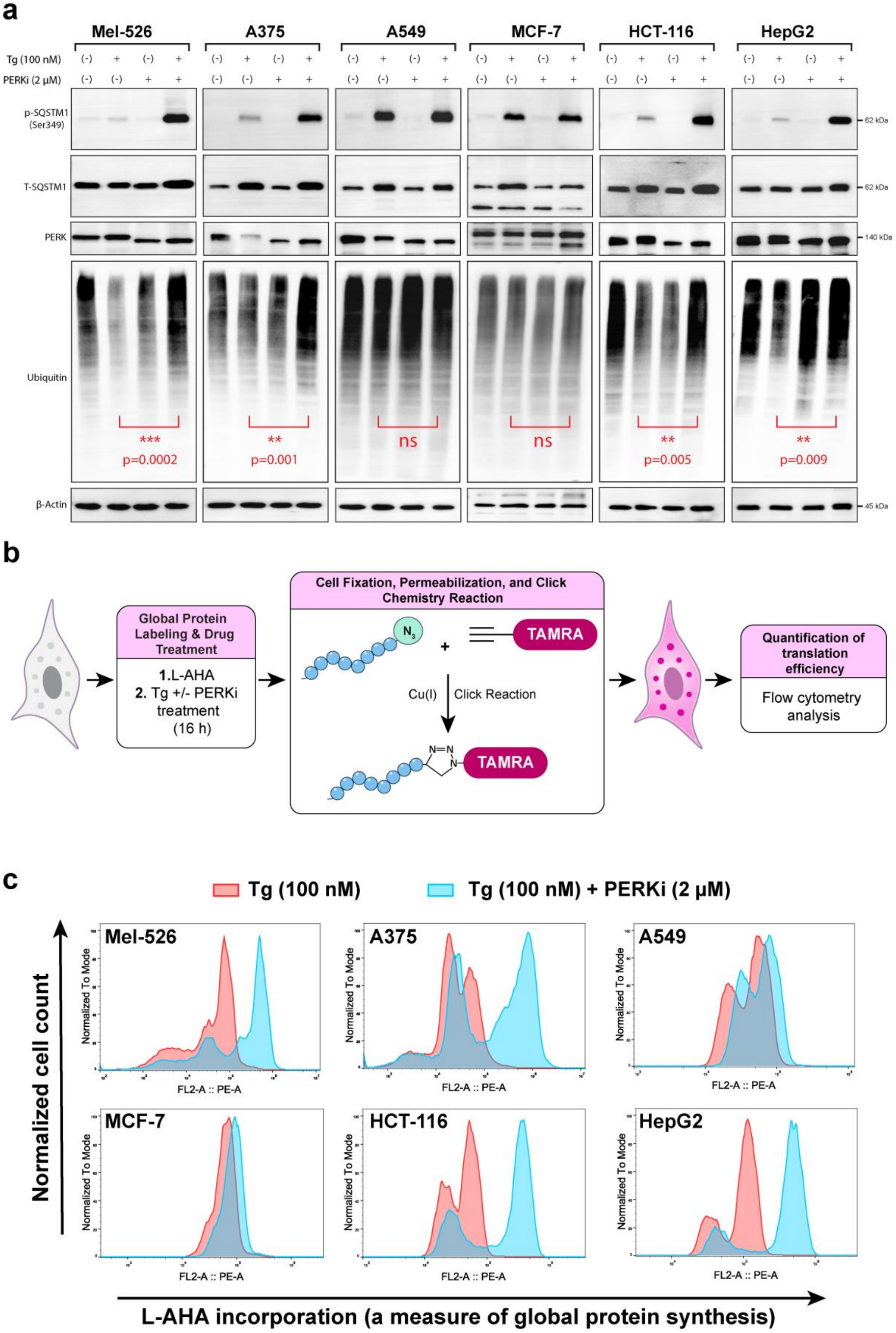
Cell-type-specific association between translational recovery and the ubiquitin–SQSTM1 stress response. **(a)** Immunoblot analysis of SQSTM1 phosphorylated at Ser349, total SQSTM1, PERK, ubiquitin conjugates, and β-actin in WT Mel-526, A375, A549, MCF-7, HCT-116, and HepG2 cells treated for 16 h with DMSO, Tg (100 nM), PERKi (2 μM), or Tg plus PERKi. For each cell line, normalized densitometric intensities of high-molecular-weight ubiquitin conjugates were analyzed by one-way ANOVA followed by Tukey’s multiple-comparisons test. Adjusted *P* values are reported for the Tg versus Tg-plus-PERKi comparison; *n* = 3 independent experiments. **(b)** Schematic overview of the assay used to measure global protein synthesis during the 16-h treatment period. Cells were incubated with L-azidohomoalanine (L-AHA) and treated with Tg (100 nM) or Tg plus PERKi (2 μM) as indicated. After fixation and permeabilization, L-AHA-labeled proteins were detected by click reaction with alkyne-TAMRA, and global protein synthesis was quantified by flow cytometry. **(c)** Flow cytometric analysis of global protein synthesis in the cell lines listed in (a), treated for 16 h with Tg (100 nM) or Tg plus PERKi (2 μM) in the presence of L-AHA, followed by click labeling with alkyne-TAMRA as described in (b). Representative immunoblots and flow-cytometry histograms from three independent experiments are shown. Source data are provided in the Source Data file.

Two response patterns emerged. In Mel-526, A375, HCT-116 and HepG2 cells, Tg plus PERKi induced greater Ser349 phosphorylation than Tg alone. In A549 and MCF-7 cells, Tg alone induced readily detectable phosphorylation, but PERK inhibition did not increase it further. PERK inhibition therefore enhanced stress-induced SQSTM1 phosphorylation in several cancer cell lines, in a context-dependent manner.

Ubiquitin conjugates followed the same pattern. In the four responsive lines, Tg plus PERKi significantly increased high-molecular-weight ubiquitin conjugates relative to Tg alone (adjusted P values in Fig. 5a), whereas no significant increase occurred in A549 or MCF-7 cells. Increased Ser349 phosphorylation and increased ubiquitin conjugates therefore coincided in the same four lines.

ER stress also raised total SQSTM1 in some lines, particularly A375, A549 and MCF-7 and, to a lesser extent, HCT-116, whereas it remained comparatively stable in Mel-526 and HepG2. These differences did not predict which lines showed enhanced Ser349 phosphorylation after PERK inhibition, so SQSTM1 abundance alone cannot explain the response.

We next asked whether protein synthesis during ER stress distinguishes the two groups. Because prolonged puromycin exposure disrupts translation and compromises viability, we monitored cumulative nascent protein synthesis with the methionine analogue L-azidohomoalanine (L-AHA).^42^ L-AHA was present throughout the 16-h treatment, and its incorporation into newly synthesized proteins was quantified by TAMRA–alkyne click chemistry and flow cytometry (Fig. 5b).

Tg plus PERKi increased L-AHA incorporation relative to Tg alone in Mel-526, A375, HCT-116 and HepG2 cells (Fig. 5c), but not comparably in A549 and MCF-7 cells, the same two lines in which PERK inhibition did not enhance SQSTM1 phosphorylation or ubiquitin-conjugate accumulation. Across the six lines, greater cumulative protein synthesis during ER stress therefore coincided with ubiquitin-conjugate accumulation and increased Ser349 phosphorylation.

Translational recovery thus distinguishes cells that mount the response from those that do not. These data are associative and, with six lines, do not establish that translational recovery directly causes the downstream changes, but they are consistent with a model in which continued protein synthesis during unresolved ER stress increases the burden on ubiquitin-dependent protein quality control.

### Combined Ser349 and Ser403 phosphomimicry enhances growth under nutrient limitation and tumor expansion in hepatocellular carcinoma

In hepatocellular carcinoma (HCC), phosphorylation of SQSTM1 at Ser349 promotes its interaction with KEAP1, resulting in persistent NRF2 activation, metabolic reprogramming, proliferation and resistance to anticancer treatment.^22^ Our data show that disrupting PERK-dependent translational control induces coordinated phosphorylation of SQSTM1 at several regulatory residues, with the strongest responses at Ser349 and Ser403 (Fig. 1b). Whether Ser403 cooperates with Ser349 to control malignant fitness has not been determined, and the multisite nature of the stress-induced response makes the question pressing.

To address it, we generated HepG2 cell lines stably expressing FLAG-tagged wild-type SQSTM1, the phosphomimetic variants S349D or S403D, or the combined S349D/S403D variant using a Sleeping Beauty transposon system (Fig. 6a). The transgenes were expressed at broadly comparable levels (Fig. 6b), limiting differences attributable to SQSTM1 abundance. In nutrient-replete medium containing 10% fetal bovine serum, all four populations showed similar growth kinetics, although S349D/S403D cells showed a modest increase over wild-type cells by day 5 (Fig. 6c). The phosphomimetic substitutions thus conferred no sustained proliferative advantage under these conditions.

**Fig. 6.**
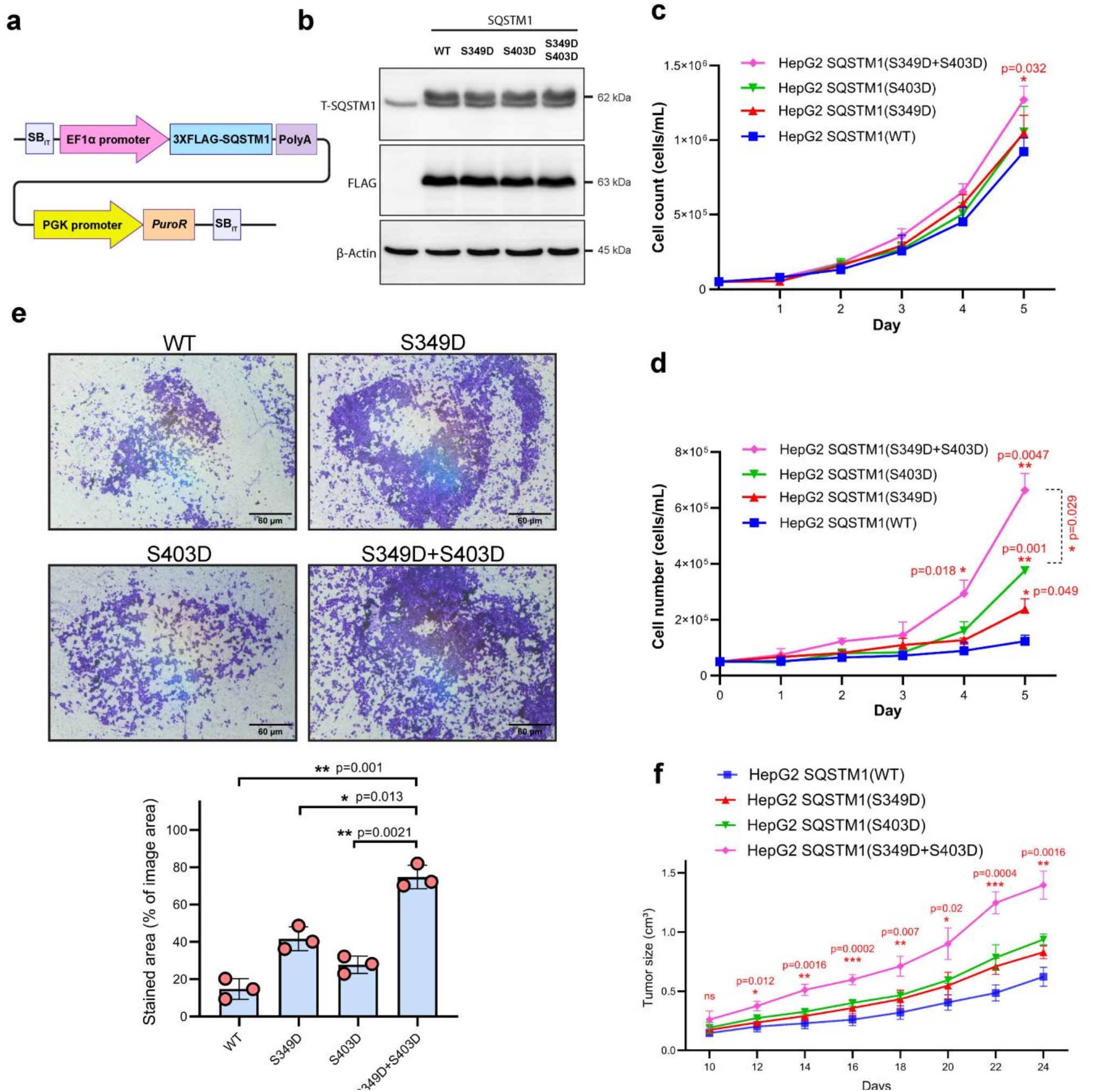
SQSTM1 S349D/S403D enhances growth under nutrient limitation and tumor expansion in HepG2 models. **(a)** Schematic of the Sleeping Beauty transposon-mediated expression cassette used to introduce FLAG-tagged WT SQSTM1 or the S349D, S403D, and S349D/S403D variants into HepG2 cells. **(b)** Immunoblot analysis of SQSTM1 and FLAG in stable HepG2 cell lines expressing the indicated variants following puromycin selection; β-actin served as a loading control. **(c, d)** Cell counts for stable HepG2 cell lines expressing the indicated SQSTM1 variants over five days in medium supplemented with 10% FBS (c) or 0.5% FBS (d). Statistical significance was assessed by two-way ANOVA followed by Tukey’s multiple-comparisons test at each time point. Adjusted *P* values are shown; *n* = 3 independent experiments. **(e)** Representative images of stable HepG2 cell lines expressing the indicated SQSTM1 variants after a Matrigel invasion assay. Scale bars, 60 μm. Differences in stained area were assessed using Welch’s one-way ANOVA, followed by Dunnett’s T3 multiple-comparisons test. The adjusted *P* value is reported (*n* = 3). **(f)** Tumor growth over 24 days in NSG mice injected subcutaneously with HepG2 cells expressing the indicated SQSTM1 variants. Statistical significance was assessed using two-way repeated-measures ANOVA with the Geisser–Greenhouse correction, followed by Tukey’s multiple-comparisons test. Adjusted *P* values for comparisons with the group with the highest mean tumor volume at each time point are shown (*n* = 5 mice per group). Source data are provided in the Source Data file.

Nutrient limitation, a constraint encountered within solid tumors, revealed clear differences. In medium containing 0.5% serum, proliferation followed a progressive hierarchy (wild type < S349D < S403D < S349D/S403D), with the double-phosphomimetic cells growing fastest (Fig. 6d). Because the advantage emerged under low-serum but not nutrient-replete conditions, the substitutions do not simply accelerate constitutive proliferation. Instead, they enhance fitness under nutrient limitation.

S349D/S403D cells also appeared more invasive than wild-type cells in Matrigel assays (Fig. 6e). The double-phosphomimetic state is thus associated with improved growth under nutrient limitation and, tentatively, a more invasive phenotype.

In NSG mice, tumors from cells expressing S349D/S403D expanded the most over 24 days and wild-type tumors the least, with the single variants intermediate (Fig. 6f). These data extend the cell-culture findings to a xenograft model.

Together, these data link the combined S349D/S403D state to greater growth under nutrient limitation and greater tumor expansion than wild-type SQSTM1, and identify Ser403 as a candidate modifier of the Ser349 phenotype. They do not by themselves define a molecular mechanism or show that the substitutions reproduce phosphorylation at these sites.

## Discussion

We identify PERK as a translation-dependent brake on SQSTM1 phosphorylation. When ER stress occurs without PERK activity, whether through an inhibitor, gene deletion, ISRIB or a non-phosphorylatable eIF2α, cells resume protein synthesis, accumulate ubiquitin conjugates and phosphorylate SQSTM1, most strongly at Ser349 and Ser403. The response is reversible, independent of NRF2 and ATF4, and sensitive to blockade of translation or ubiquitin conjugation. SQSTM1 phosphorylation has largely been studied downstream of growth signaling, autophagy induction and oxidative stress;^12,16–18,25^ our results add the PERK–eIF2α arm of the UPR as a regulator of this modification.

Our data fit a model in which PERK-dependent translational attenuation limits the flux of newly synthesized, misfolded proteins into ubiquitin-dependent quality control (Fig. 7). When attenuation is lost, continued synthesis during unresolved ER stress increases the substrate load. Restored protein synthesis tracked with phosphorylation over time and across cell lines; cycloheximide and TAK-243 suppressed the response; proteasome and p97 inhibition enhanced it; and BiP, ubiquitin and ER-luminal TurboID-labeled proteins were found in SQSTM1 complexes. Together, these observations point to ubiquitinated, ER-derived proteins, possibly handled through ERAD, as a trigger for SQSTM1 engagement and phosphorylation. This remains a model. The p97 and TurboID data do not prove an ER origin for the substrates, the kinases that phosphorylate SQSTM1 in this setting are unidentified, and the sensitivity to Torin-1 suggests a contribution from mTORC1 signaling that we could not separate from effects on protein synthesis.

**Fig. 7.**
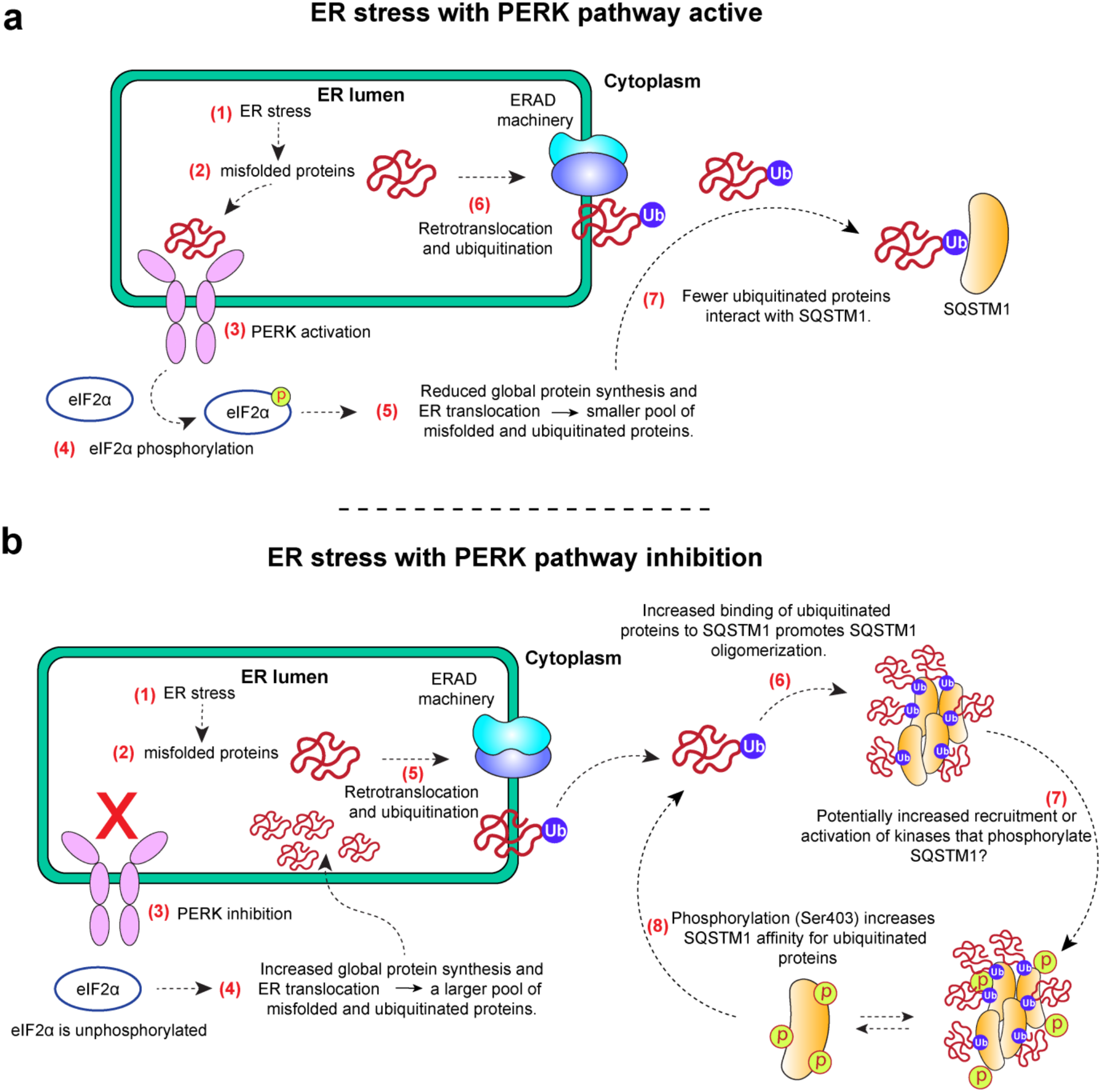
Proposed model: PERK-dependent translational attenuation restrains a ubiquitin-dependent SQSTM1 phosphorylation program. **(a)** With intact PERK signaling, ER stress generates misfolded proteins, which activate PERK. Active PERK phosphorylates eIF2α and attenuates global protein synthesis. The reduction in protein synthesis during ER stress decreases protein translocation into the ER and lowers the misfolded protein load. Some misfolded proteins are still proposed to undergo ERAD and be retrotranslocated into the cytoplasm, where few of them interact with SQSTM1. **(b)** During ER stress with inhibition of the PERK pathway, more misfolded proteins accumulate in the ER. This is proposed to increase retrotranslocation of ubiquitinated proteins into the cytoplasm through ERAD. When many such misfolded proteins are present in the cytoplasm, SQSTM1 interacts with them and oligomerizes. We propose that this oligomerization enhances the recruitment or activation of kinase(s) that phosphorylate SQSTM1. Once phosphorylated (Ser403), SQSTM1 is proposed to have a higher affinity for ubiquitinated proteins, generating a positive feedback loop. P, phosphate; Ub, ubiquitin.

Phosphorylation of Ser349 is best known for enhancing KEAP1 binding and NRF2 activation,^19^ yet the response described here did not require NRF2. Stress-induced SQSTM1 phosphorylation therefore lies upstream of, or parallel to, NRF2 signaling in this context. Whether phospho-Ser349 SQSTM1 generated by PERK inhibition engages KEAP1 and drives NRF2 targets, and how Ser403 phosphorylation alters cargo binding in this setting, remain to be tested.

The heterogeneity across cell lines may be clinically relevant, because a PERK inhibitor, HC-5404, has completed a Phase 1a study in patients with advanced solid tumors (ClinicalTrials.gov identifier NCT04834778).^27,43^ In A549 and MCF-7 cells, PERK inhibition neither restored protein synthesis nor enhanced SQSTM1 phosphorylation, whereas in four other lines it did both. If this variation extends to tumors, translational recovery could identify cancers in which PERK inhibition provokes an adaptive SQSTM1 response, and combinations that limit ubiquitin conjugation or SQSTM1 phosphorylation could be explored. These are hypotheses: our experiments used a tool inhibitor in cultured cells and a panel of six lines.

The phosphomimetic experiments suggest a functional consequence. Combined S349D/S403D substitutions gave the strongest growth advantage under low serum and the largest tumors, with the double mutant exceeding either single substitution, which implies that Ser403 modifies the Ser349 phenotype. The advantage emerged under nutrient limitation rather than in replete medium, which fits a role in stress adaptation rather than constitutive growth promotion. Because phosphomimetic substitutions only approximate phosphorylation and were expressed alongside endogenous SQSTM1, the next steps are to test whether non-phosphorylatable S349A/S403A variants blunt fitness under stress and whether PERK-deficient tumors show increased SQSTM1 phosphorylation and growth in vivo.

Our study has limitations. Much of the mechanism rests on pharmacology (cycloheximide, Torin-1, TAK-243, CB-5083 and okadaic acid) with pleiotropic effects, complemented by genetic approaches only for PERK, NRF2, ATF4 and eIF2α. Immunoprecipitation of total SQSTM1 does not reveal which interactions depend on phosphorylation. The cross-cell-line analysis is associative and rests on six lines. Most mechanistic work used Mel-526 cells and focused on Ser349, and the in vivo work used a single HCC xenograft model. Even so, the data show that PERK-controlled translation gates a ubiquitin-dependent SQSTM1 phosphorylation program and that a Ser349/Ser403 phosphorylation state is associated with tumor-cell fitness under stress.

## Materials and methods

### Drugs and chemicals

Thapsigargin (Fermentek, cat. no. THP-001), ISRIB (Sigma-Aldrich, cat. no. SML0843), GSK2606414 (Tocris Bioscience, cat. no. 5107), Tunicamycin (abcam #ab120296), Nelfinavir (MedChemExpress, cat. No. HY-15287), Doxycycline (MedChemExpress, cat. no. HY-N0565B), Bortezomib (Sigma-Aldrich, 5.04314), Cycloheximide (Sigma-Aldrich, cat. no. C7698), Cyclopiazonic acid (Cayman, cat. no. 11326), Puromycin Dihydrochloride (Sigma-Aldrich, cat. no. P9620), Torin-1 (MedChemExpress, cat. No. HY-13003), TAK-243 (MedChemExpress, cat. no. HY-100487), Okadaic acid (Cayman Chemicals, cat. no. 10011490), and CB5083 (MedChemExpress, cat. No. HY-12861).

### Cell lines and culture conditions

The human melanoma cell line Mel-526 was kindly provided by the laboratory of Boaz Tirosh (Case Western Reserve University, Cleveland, OH, USA). All other cell lines were purchased from American Type Culture Collection (ATCC): A-375 (ATCC: CRL-1619), A549 (ATCC: CCL-185), HepG2 (ATCC: HB-8065), HCT-116 (ATCC: CCL-247), and MCF-7 (ATCC: HTB-22). Cells were cultured in Dulbecco’s modified Eagle’s medium (DMEM; Sigma-Aldrich, cat. no. D5796). Media were supplemented with 10% fetal bovine serum (FBS; Sigma-Aldrich, cat. no. F7524, lot no. 022M3395) and penicillin (100 U)-streptomycin (100 µg) solution (Diagnovum, cat. no. D019) and cultured under a humidified atmosphere of 5% CO2 in air at 37 °C. Passaging of pre-confluent cultures was performed by trypsinization with 0.05% trypsin-EDTA (Diagnovum, cat. no. D705) for 5 min at 37 °C. Cells were transferred to 10 mL of cell culture medium, and centrifuged for 5 min at 1200 x g. The supernatant was discarded, and the cells were re-suspended in fresh medium. Cell number and viability were quantified using CellDrop™ Automated Cell Counters DeNovix (Labgene Scientific, Chatel-Saint-Denis, France).

### Western blotting

Cells were harvested, centrifuged at 1000 × g for 5 min, and washed twice in cold PBS. For cell lysis, RIPA buffer supplemented with protease and phosphatase inhibitor cocktail (TargetMOI, C0001, C0002, and C0003) was added to the cell pellet and the mixture was vortexed for 20 min at 4 °C. Lysates were cleared by centrifugation at 12,000 × g for 30 min at 4 °C. 5× reduced Laemmli sample buffer was added, and the samples were boiled for 5 min at 95 °C, and loaded on SDS-PAGE. Protein quantification was performed using a QPRO-BCA Kit Standard (Cyanagen, cat. no. PRTD1,0500). Following SDS-PAGE, gels were transferred to PVDF membranes. Membranes were blocked with 10% skim milk in TBST buffer at room temperature for 1 h and washed three times before incubating in primary antibody for at least 16h. The following primary antibodies were used (at 1:1000 dilution): rabbit anti T-SQSTM1 (Cell Signalling, cat. No. 23214, Monoclonal), rabbit anti p-SQSTM1(Ser349) (Cell Signalling, cat. no. 16177, Monoclonal), rabbit anti p-SQSTM1(Ser366) (Cell Signalling, cat. no. 26317, Monoclonal), rabbit anti p-SQSTM1 (Thr269/Ser272) (Cell Signalling, cat. no. 13121, Monoclonal), rabbit anti p-SQSTM1(Ser403) (Cell Signalling, cat. no. 39786, Monoclonal), rabbit anti p-4E-BP1 (Thr37/46) (Cell Signalling, cat. no. 2855, Monoclonal), rabbit anti Ubiquitin (Cell Signalling, cat. no. 43124, Monoclonal), rabbit anti PERK (Cell Signalling, cat. no. 3192S, Monoclonal), rabbit anti IRE1α (Cell Signalling, cat. no. 3294S, Monoclonal), rabbit anti ATF6 (Cell Signalling, cat. no. 65880S, Monoclonal), rabbit anti β-tubulin (Cell Signaling, cat. no. 2146S, Polyclonal), mouse anti α-actinin (Cell Signaling, cat. no. 69758S, Monoclonal), mouse anti β-Actin (Cell Signaling, cat. no. 3700, Monoclonal), rabbit anti NRF2 (Cell Signaling, cat. no. 12721, Monoclonal), rabbit anti ATF4 (Cell Signaling, cat. no. 11815S, Monoclonal), rabbit anti BiP (Cell Signaling, cat. no. 3177, Monoclonal), mouse monoclonal M2 anti FLAG (Sigma-Aldrich, cat. no. F1804), HRP-streptavidin (R&D systems, cat. No. DY998). Secondary HRP-conjugated goat anti-rabbit (cat. no. 111-035-144, polyclonal) and anti-mouse (cat. no. 115-035-003, polyclonal) antibodies were purchased from Jackson Immunoresearch, West Grove, PA, and used at a 1:10,000 dilution. BG245 Prestained Protein Ladder (11-245kDa) (BioGate, cat. no. BG-PM03) was used as a protein molecular weight marker set. Blots were developed using ChemiDoc™ Imaging System (Bio-Rad, USA, cat. no. 12003153), and images were analyzed using Bio-Rad Image Lab 6.1. All uncropped and unprocessed western blot images are provided in the Source Data file.

### Co-immunoprecipitation (Co-IP)

Cells were harvested, transferred to 2-mL microcentrifuge tubes, and washed three times with PBS. Cell pellets were lysed in 1 mL of ice-cold, non-denaturing lysis buffer (1% Triton X-100, 0.5% NP-40, 150 mM NaCl, 10 mM Tris-HCl, pH 7.4, and 1 mM EDTA) supplemented with protease and phosphatase inhibitors. Lysates were incubated with gentle agitation for 30 min at 4 °C and clarified by centrifugation at approximately 14,000 × *g* for 30 min at 4 °C. The supernatants were transferred to fresh tubes, and protein concentrations were determined using the QPRO-BCA Protein Assay Kit (Cyanagen, cat. no. PRTD1,0500). Equal amounts of protein from each sample were pre-cleared with 100 µL of pre-washed agarose beads (washed three times with lysis buffer) for 30–60 min at 4 °C with rotation. After brief centrifugation (1–2 min at 14,000 × *g*), 850 µL of each pre-cleared lysate was transferred to a fresh tube, and 5 µL of monoclonal anti-SQSTM1 antibody (Cell Signaling Technology, cat. no. 23214) was added. Samples were incubated overnight at 4 °C. A 100-µL aliquot of total lysate was reserved as the input control. The remaining lysate was transferred to pre-washed Protein A beads (IPA 400 Fast Flow Immobilized rProtein A, RepliGen) and incubated for 2 h at room temperature with rotation. The beads were pelleted by centrifugation, and the supernatant was discarded. Beads were washed three times with 1 mL of wash buffer (PBS containing 0.2% Triton X-100) and then three times with PBS. Samples were either sent to a proteomics facility or prepared for Western blotting by adding 200 µL of 1× Laemmli sample buffer and heating at 98 °C for 5 min.

### MTT cell viability assay

Cells were seeded in 96-well plates at 10,000 cells per well in 100 µL of medium. Cell-free wells containing medium alone were included as blanks. MTT stock (3 mM in PBS) was added to each well (40 µL per well), and the plate was incubated for 5 h at 37 °C, protected from light. After incubation, 115 µL was removed from each well, leaving 25 µL. DMSO (100 µL) was added, and the plate was mixed to dissolve the formazan. After a further 10-min incubation at 37 °C, absorbance was measured at 540 nm. Blank absorbance was subtracted from all readings.

### Plasmid construction

Gene expression vectors were generated using either restriction enzyme-based cloning or Gibson assembly. DNA fragments were purchased from Twist Bioscience (Gateway Blvd, South San Francisco, USA). For restriction enzyme cloning, plasmids were digested with restriction enzymes (New England Biolabs, Ipswich, MA, USA) and ligated using T4 DNA ligase (Thermo Scientific, cat. no. EL0011). Digested plasmid backbones were dephosphorylated using Quick CIP (New England Biolabs, cat. no. M0289L). PCR reactions were performed using Q5 High-Fidelity DNA Polymerase (New England Biolabs, cat. no. M0491L).

For Gibson assembly (New England Biolabs, cat. no. E2611L), PCR products were amplified using primers containing 20 bp overlaps complementary to the ends of the linearized vector. Detailed information on plasmid construction is provided in Supplementary Table S1.

Plasmids were transformed into XL10-Gold® ultra-competent *Escherichia coli* (New England Biolabs, cat. no. C2992), propagated, and purified using a plasmid miniprep kit (Zymo Research, Irvine, CA, USA, cat. no. D4054) or a PureLink HiPurePlasmid Midiprep Kit (Invitrogen, cat. no. K210005).

### Cell transfection

Cells were seeded in 6-well plates in complete medium 24 h before plasmid transfection. Lipofectamine 3000 Transfection Reagent (Thermo Fisher Scientific, cat. no. 11668030) was used according to the manufacturer’s instructions, with serum- and antibiotic-free minimum essential medium (MEM; Thermo Fisher Scientific, cat. no. 11095080) used to prepare the transfection mixture. The mixture was added dropwise to the cells, and the plates were incubated for 12 h.

### Expression plasmids generation and Stable cell line generation

For stable integration, genes of interest were cloned into Tier 3 plasmids containing Sleeping Beauty transposon integration sites flanking the expression cassette, which included a fluorescent reporter and/or an antibiotic resistance marker for selection.^44^ The plasmids were co-transfected with the Sleeping Beauty transposase plasmid pSB100x^45^ at a 1:5 ratio to promote genomic integration. After transfection, cells were selected with antibiotics for five days. Fluorescence-positive cells were then isolated by cell sorting using a BD FACSAria Fusion cell sorter.

### Generation of knockout (KO) cell lines using CRISPR–Cas9

Guide RNAs (gRNAs) were designed using the IDT Custom gRNA Design Tool. Guides with high predicted on-target efficiency and low predicted off-target effects were selected. gRNA cloning and plasmid preparation were performed according to the protocol described by Feng Zhang *et al.*,^46^ using the pSpCas9(BB)-2A-GFP (PX458) vector. Cells were transfected with the plasmids, and single cells were sorted into 96-well plates. Clonal populations were expanded, and knockout was confirmed by Western blotting. Three independent clones were selected for each knockout. The gRNAs sequences used in this study are listed in Supplementary Table S2.

### SUnSET assay for translation assessment

Cells were treated with the indicated compounds for the specified durations. Immediately before collection, puromycin was added directly to the culture medium at a final concentration of 2 µg/mL, and cells were incubated for 10 min at 37 °C. Cells were then harvested, washed once with ice-cold PBS, and lysed in cold RIPA buffer. Protein concentrations were determined, and equal amounts of protein were separated by SDS–PAGE and analyzed by Western blotting. Puromycin incorporation was detected using a mouse monoclonal anti-puromycin antibody (Merck Millipore, cat. no. MABE343). A no-puromycin control was included for each cell line.

### Cell fractionation and proteinase K protection assay

Cytosolic and membrane fractionation: Cells were harvested, washed twice with ice-cold PBS, and resuspended in digitonin solution prepared in assay buffer (50 mM Tris-HCl, pH 7.5, and 250 mM sucrose). After incubation with digitonin (120 µg/mL) for 5 min at room temperature and 10 min on ice, samples were centrifuged at 14,000 × *g* for 30 min at 4 °C to separate the cytosolic supernatant from the membrane-containing pellet. The pellet was washed three times with assay buffer and gently resuspended in ice-cold assay buffer.

Proteinase K protection assay: The cytoplasmic and the Membrane fractions were treated with proteinase K (100 µg/mL) alone or with proteinase K (100 µg/mL) plus 1% Triton X-100. Samples were incubated for 30 min at 30 °C with gentle mixing. Digestion was stopped by adding PMSF, followed by Laemmli buffer. Samples were heated at 95 °C for 5 min and analyzed by SDS–PAGE and Western blotting.

### Confocal microscopy

Cells were seeded in eight-well chamber slides at a density of 2 × 10⁴ cells per well. The following day, the medium was replaced with fresh medium containing the indicated compounds, and the cells were incubated for 16 h. Cells were washed three times with ice-cold PBS and fixed with 400 µL of 4% paraformaldehyde in PBS for 10 min at room temperature. After washing with PBS, cells were permeabilized with 0.25% Triton X-100 for 10 min and blocked with 2% BSA in PBS for 30 min. Cells were incubated overnight at 4 °C with anti-phospho-SQSTM1 primary antibody (p-SQSTM1 Ser349; Cell Signaling, monoclonal antibody, cat. no. 16177) diluted 1:250. After washing, cells were incubated for 1 h at room temperature with Alexa Fluor 647 AffiniPure goat anti-rabbit IgG (H+L) secondary antibody (Jackson ImmunoResearch Laboratories, cat. no. 111-605-003) diluted 1:500. Cells were then washed three times with PBS, and 200 µL of ProLong Gold Antifade Reagent with DAPI (Cell Signaling Technology, cat. no. 8961S) was added to each well. Images were acquired using a Nikon microscope and processed with Nikon NIS-Elements Viewer.

### Assessment of global protein synthesis by L-AHA labeling, click chemistry, and flow cytometry

Cells were incubated with the indicated pharmacological treatments along with 50 µM L-azidohomoalanine (AHA; Sigma-Aldrich, cat. no. 900892) for 16 h. Cells were washed twice with PBS, fixed with 4% paraformaldehyde for 10 min at room temperature, and permeabilized with 0.1% saponin for 10 min. The click reaction was performed in PBS containing 10 µM TAMRA-alkyne (Sigma-Aldrich, cat. no. 900932), 1 mM CuSO₄ (Sigma-Aldrich, cat. no. 209198), 1 mM THPTA (Sigma-Aldrich, cat. no. 762342), 1 mM aminoguanidine hydrochloride (Sigma-Aldrich, cat. no. 396494), 0.1% saponin, and freshly prepared 10 mM sodium ascorbate (Sigma-Aldrich, cat. no. 11140) for 1 h at room temperature. Cells were then washed three times with PBS, passed through a 100-µm cell strainer into FACS tubes, and analyzed using a CytoFLEX flow cytometer. Data were analyzed using FlowJo v10.

### Matrigel invasion assay

Millicell cell culture inserts (12-mm diameter, 8-µm pore size; Merck, cat. no. PI8P01250) were coated with 100 µL of ECM gel (Merck, cat. no. E1270) diluted to 2 mg/mL in ice-cold, serum-free DMEM. The inserts were incubated at 37 °C for 2 h to allow the gel to solidify. Cells cultured in DMEM supplemented with 10% FBS were harvested, washed twice with serum-free DMEM, and resuspended at 5 × 10⁵ cells/mL. The lower wells were filled with 1.5 mL of DMEM containing 10% FBS, and 1 × 10⁵ cells were added to each insert. After incubation at 37 °C for 24 h, non-invading cells and residual ECM gel were removed from the upper surface of the membrane using a cotton swab. Cells on the underside of the membrane were fixed with 5% glutaraldehyde for 10 min and stained with 1% crystal violet in 2% ethanol for 20 min. The percentage of image area occupied by stained cells was quantified using Fiji/ImageJ in randomly selected fields.

### Proteomic analysis

#### LC-MS analysis

Analysis was performed at the Stein Family Mass Spectrometry Center in the Silberman Institute of Life Sciences, Hebrew University of Jerusalem.

#### Sample preparation

Proteins were denatured by resuspending washed beads in 100 µL of 8 M urea/10 mM DTT/25 mM Tris-HCl pH 8 incubated at RT for 30 min. Proteins were then alkylated using 55 mM iodoacetamide and incubated for an additional 30 min in the dark with gentle shaking. Urea was diluted using Tris-HCl 25 mM, pH 8 to less than 1 M and 0.4 µg sequencing grade trypsin (Promega, USA) was added to each sample and incubated for 18 hours at 37°C with gentle agitation. The resulting tryptic peptides were acidified and desalted on homemade C18 stage tips (Rappsilber J, Mann M, Ishihama Y. Protocol for micro-purification, enrichment, pre-fractionation and storage of peptides for proteomics using StageTips. Nat Protoc. 2007;2(8):1896-906.). From each sample 0.35 µg (determined by absorbance at 280 nm) was injected into the mass spectrometer for analysis.

#### LC-MS/MS analysis

MS analysis was performed using a Q Exactive HF mass spectrometer (Thermo Fisher Scientific, Waltham, MA, USA) coupled on-line to a Dionex Ultimate 3000 (Thermo Fisher Scientific, Waltham, MA, USA) UHPLC. Peptides were separated at a flow rate of 300 nl/min using a 66-minute gradient of 1% to 50% acetonitrile on an Aurora Ultimate XT 25×75 column (IonOpticks, Australia). Survey scans (300–1,650 m/z, target value 3E6 charges, maximum ion injection time 20 ms) were acquired at a resolution of 120,000, and up to 15 of the most abundant precursor ions were dynamically selected for fragmentation by higher energy collisional dissociation (HCD; normalized collision energy 27, isolation window 1.6 m/z, “peptide preferred” option selected). The MS/MS scans were acquired at a resolution of 15,000, AGC target value 2E5 charges, maximum ion injection time of 100 ms. Dynamic exclusion was 30 s. Data were acquired using Xcalibur software (Thermo Fisher Scientific). To avoid carryover, the column was washed with 80% acetonitrile, 0.1% formic acid and then equilibrated in 1% acetonitrile between samples.

#### MS data analysis

Mass spectrometry data were processed using the MaxQuant computational platform. Peak lists were searched against the human proteome (UP000005640) downloaded from UniProtKB on 17/08/2025 containing 105,699 sequences (including reviewed isoforms). The search included cysteine carbamidomethylation as a fixed modification, N-terminal acetylation and oxidation of methionine as variable modifications and allowed up to two miscleavages. The match-between-runs option was used. Peptides with a length of at least seven amino acids were considered and the required FDR was set to 1% at the peptide and protein level. Relative protein quantification in MaxQuant was performed using the label-free quantification (LFQ) algorithm (Cox, J. et al. MaxLFQ allows accurate proteome-wide label-free quantification by delayed normalization and maximal peptide ratio extraction. Mol. Cell. Proteomics 13, 2513–2526 (2014)). Statistical analysis was performed using the Perseus statistical package (Tyanova S, Temu T, Sinitcyn P, Carlson A, Hein MY, Geiger T, Mann M, Cox J. Nat Methods. 2016 Sep;13(9):731-40. doi: 10.1038/nmeth.3901. Epub 2016 Jun 27, PMID: 27348712. The Perseus computational platform for comprehensive analysis of (prote)omics data.). Three independent biological replicates were analyzed per condition. Proteins with at least three valid LFQ values in at least one condition were retained for statistical analysis. Differential abundance was assessed using a two-sided *t*-test in Perseus. FDR was controlled at 5%, and proteins with an FDR-adjusted value below 0.05 were considered significantly differentially abundant.

### ER protein labeling using Sec61β–TurboID

Mel-526 cells stably expressing Sec61β–V5–TurboID from the pSH-132 plasmid (Supplementary Table S1)^41^ were seeded from the same cell pool and treated with the indicated pharmacological agents for 16 h in the presence or absence of biotin (50 μM). Cells were then harvested and subjected to cell fractionation and proteinase K protection assays, as described in “Cell fractionation and proteinase K protection assay.”

### Cell proliferation assay

Cells were seeded in 96-well plates at a density of 20,000 cells per well in 0.2 mL of medium. At the same time each day, the medium was removed, and the cells were trypsinized, harvested, and counted using a CellDrop™ Automated Cell Counter (DeNovix; Labgene Scientific, Châtel-Saint-Denis, France). Three wells were measured at each time point.

### Animal experiments

All animal experiments were conducted in accordance with the authorization granted by the Hebrew University, the Israeli Law for the Prevention of Cruelty to Animals (1994), and the regulations of the University Ethics Committee for the Care and Use of Laboratory Animals (research approval no. HU-26-18187-5). Experiments were performed at the Faculty of Medicine, Hebrew University of Jerusalem, Israel, by Ilinca-Maria Igescu (license no. 25126) and Dr. Mohamed Mahameed (license no. 23670). Five-week-old male and female NSG mice (NOD.Cg-*Prkdc*^scid *Il2rg*^tm1Wjl/SzJ) were purchased from The Jackson Laboratory (Bar Harbor, ME 04609, USA). Animals were housed at 22 °C and 50% humidity under a 12-h light–dark cycle, with ad libitum access to standard chow and drinking water. Animals were randomly assigned to experimental groups. Before injection, hair was removed from the dorsal area using a commercial depilatory cream (Veet). Each mouse was injected subcutaneously in the back with 1 × 10⁶ cells in 250 µL PBS. Tumor size was measured using a digital caliper. Five mice were included in each group. Tumor volume was calculated as L×W²/2, where L is the longest tumor diameter and W is the perpendicular width. The humane endpoint was a tumor volume of 1.5 cm³.

### Statistical analysi

Statistical analyses were performed using GraphPad Prism 11 and the tests specified in the corresponding figure legends. Differences were considered statistically significant at *P* < 0.05. The statistical tests and significance levels are reported in the figures and figure legends.

## Figures

Figures were generated using Adobe Illustrator 2025 software.

## Funding and author contributions

This work was supported by the Israel Science Foundation (ISF) through the Beresheet Program (Grant No. 4081/25), Israel Cancer Research Fund (Grant No. CDA-26-1636455), and the Israel Cancer Association (Grant No. 202601656). M.M. and I.M.I. designed the study. I.M.I., S.B., A.S., S.M., R. Barhoum, R. Badawia, and S.K.M. performed the experiments. I.M.I. and M.M. analyzed the data and wrote the manuscript.

## Data availability

The authors declare that all data generated in this study are included in the paper, the Supplementary Information, and the Source Data file. Any additional relevant data are available from the authors upon request. Source data are provided with this paper.

## References

1. Wang, M. & Kaufman, R. J. The impact of the endoplasmic reticulum protein-folding environment on cancer development. Nat. Rev. Cancer 14, 581–597 (2014).

2. Bi, M. et al. ER stress-regulated translation increases tolerance to extreme hypoxia and promotes tumor growth. EMBO J. 24, 3470–3481 (2005).

3. Walter, P. & Ron, D. The unfolded protein response: from stress pathway to homeostatic regulation. Science 334, 1081–1086 (2011).

4. Hetz, C., Zhang, K. & Kaufman, R. J. Mechanisms, regulation and functions of the unfolded protein response. Nat. Rev. Mol. Cell Biol. 21, 421–438 (2020).

5. Harding, H. P., Zhang, Y. & Ron, D. Protein translation and folding are coupled by an endoplasmic-reticulum-resident kinase. Nature 397, 271–274 (1999).

6. Harding, H. P. et al. Regulated translation initiation controls stress-induced gene expression in mammalian cells. Mol. Cell 6, 1099–1108 (2000).

7. Yoshida, H., Matsui, T., Yamamoto, A., Okada, T. & Mori, K. XBP1 mRNA is induced by ATF6 and spliced by IRE1 in response to ER stress to produce a highly active transcription factor. Cell 107, 881–891 (2001).

8. Haze, K., Yoshida, H., Yanagi, H., Yura, T. & Mori, K. Mammalian transcription factor ATF6 is synthesized as a transmembrane protein and activated by proteolysis in response to endoplasmic reticulum stress. Mol. Biol. Cell 10, 3787–3799 (1999).

9. Tabas, I. & Ron, D. Integrating the mechanisms of apoptosis induced by endoplasmic reticulum stress. Nat. Cell Biol. 13, 184–190 (2011).

10. Johansen, T. & Lamark, T. Selective autophagy mediated by autophagic adapter proteins. Autophagy 7, 279–296 (2011).

11. Pankiv, S. et al. p62/SQSTM1 binds directly to Atg8/LC3 to facilitate degradation of ubiquitinated protein aggregates by autophagy. J. Biol. Chem. 282, 24131–24145 (2007).

12. Komatsu, M. et al. The selective autophagy substrate p62 activates the stress responsive transcription factor Nrf2 through inactivation of Keap1. Nat. Cell Biol. 12, 213–223 (2010).

13. Jain, A. et al. p62/SQSTM1 is a target gene for transcription factor NRF2 and creates a positive feedback loop by inducing antioxidant response element-driven gene transcription. J. Biol. Chem. 285, 22576–22591 (2010).

14. Yang, Y. et al. Cytoplasmic DAXX drives SQSTM1/p62 phase condensation to activate Nrf2-mediated stress response. Nat. Commun. 10, 3759 (2019).

15. Matsumoto, G., Wada, K., Okuno, M., Kurosawa, M. & Nukina, N. Serine 403 phosphorylation of p62/SQSTM1 regulates selective autophagic clearance of ubiquitinated proteins. Mol. Cell 44, 279– 289 (2011).

16. Ichimura, Y. et al. Phosphorylation of p62 activates the Keap1-Nrf2 pathway during selective autophagy. Mol. Cell 51, 618–631 (2013).

17. Pilli, M. et al. TBK-1 promotes autophagy-mediated antimicrobial defense by controlling autophagosome maturation. Immunity 37, 223–234 (2012).

18. Lim, J. et al. Proteotoxic stress induces phosphorylation of p62/SQSTM1 by ULK1 to regulate selective autophagic clearance of protein aggregates. PLoS Genet. 11, e1004987 (2015).

19. Katsuragi, Y., Ichimura, Y. & Komatsu, M. Regulation of the Keap1–Nrf2 pathway by p62/SQSTM1. Curr. Opin. Toxicol. 1, 54–61 (2016).

20. Moscat, J. & Diaz-Meco, M. T. p62 at the crossroads of autophagy, apoptosis, and cancer. Cell 137, 1001–1004 (2009).

21. Duran, A. et al. The signaling adaptor p62 is an important NF-κB mediator in tumorigenesis. Cancer Cell 13, 343–354 (2008).

22. Saito, T. et al. p62/Sqstm1 promotes malignancy of HCV-positive hepatocellular carcinoma through Nrf2-dependent metabolic reprogramming. Nat. Commun. 7, 12030 (2016).

23. Inami, Y. et al. Persistent activation of Nrf2 through p62 in hepatocellular carcinoma cells. J. Cell Biol. 193, 275–284 (2011).

24. Todoric, J. et al. Stress-activated NRF2-MDM2 cascade controls neoplastic progression in pancreas. Cancer Cell 32, 824–839 (2017).

25. Armeli, F., Mengoni, B., Laskin, D. L. & Businaro, R. Interplay among oxidative stress, autophagy, and the endocannabinoid system in neurodegenerative diseases: role of the Nrf2-p62/SQSTM1 pathway and nutraceutical activation. Curr. Issues Mol. Biol. 46, 6868–6884 (2024).

26. Thastrup, O., Cullen, P. J., Drøbak, B. K., Hanley, M. R. & Dawson, A. P. Thapsigargin, a tumor promoter, discharges intracellular Ca²⁺ stores by specific inhibition of the endoplasmic reticulum Ca²⁺-ATPase. Proc. Natl Acad. Sci. USA 87, 2466–2470 (1990).

27. Axten, J. M. et al. Discovery of 7-methyl-5-(1-{[3-(trifluoromethyl)phenyl]acetyl}-2,3-dihydro-1H-indol-5-yl)-7H-pyrrolo[2,3-d]pyrimidin-4-amine (GSK2606414), a potent and selective first-in-class inhibitor of protein kinase R (PKR)-like endoplasmic reticulum kinase (PERK). J. Med. Chem. 55, 7193–7207 (2012).

28. Mahameed, M. et al. Pharmacological induction of selective endoplasmic reticulum retention as a strategy for cancer therapy. Nat. Commun. 11, 1304 (2020).

29. Seidler, N. W., Jona, I., Vegh, M. & Martonosi, A. Cyclopiazonic acid is a specific inhibitor of the Ca²⁺-ATPase of sarcoplasmic reticulum. J. Biol. Chem. 264, 17816–17823 (1989).

30. Rojas-Rivera, D. et al. When PERK inhibitors turn out to be new potent RIPK1 inhibitors: critical issues on the specificity and use of GSK2606414 and GSK2656157. Cell Death Differ. 24, 1100– 1110 (2017).

31. Cullinan, S. B. et al. Nrf2 is a direct PERK substrate and effector of PERK-dependent cell survival. Mol. Cell. Biol. 23, 7198–7209 (2003).

32. Sidrauski, C. et al. Pharmacological brake-release of mRNA translation enhances cognitive memory. eLife 2, e00498 (2013).

33. Sekine, Y. et al. Mutations in a translation initiation factor identify the target of a memory-enhancing compound. Science 348, 1027–1030 (2015).

34. Zyryanova, A. F. et al. Binding of ISRIB reveals a regulatory site in the nucleotide exchange factor eIF2B. Science 359, 1533–1536 (2018).

35. Schmidt, E. K., Clavarino, G., Ceppi, M. & Pierre, P. SUnSET, a nonradioactive method to monitor protein synthesis. Nat. Methods 6, 275–277 (2009).

36. Thoreen, C. C. et al. An ATP-competitive mammalian target of rapamycin inhibitor reveals rapamycin-resistant functions of mTORC1. J. Biol. Chem. 284, 8023–8032 (2009).

37. Hyer, M. L. et al. A small-molecule inhibitor of the ubiquitin activating enzyme for cancer treatment. Nat. Med. 24, 186–193 (2018).

38. Ye, Y., Meyer, H. H. & Rapoport, T. A. The AAA ATPase Cdc48/p97 and its partners transport proteins from the ER into the cytosol. Nature 414, 652–656 (2001).

39. Anderson, D. J. et al. Targeting the AAA ATPase p97 as an approach to treat cancer through disruption of protein homeostasis. Cancer Cell 28, 653–665 (2015).

40. Branon, T. C. et al. Efficient proximity labeling in living cells and organisms with TurboID. Nat. Biotechnol. 36, 880–887 (2018).

41. Kim, K.-E. et al. Dynamic tracking and identification of tissue-specific secretory proteins in the circulation of live mice. Nat. Commun. 12, 5204 (2021).

42. Dieterich, D. C., Link, A. J., Graumann, J., Tirrell, D. A. & Schuman, E. M. Selective identification of newly synthesized proteins in mammalian cells using bioorthogonal noncanonical amino acid tagging (BONCAT). Proc. Natl Acad. Sci. USA 103, 9482–9487 (2006).

43. Atkins, C. et al. Characterization of a novel PERK kinase inhibitor with antitumor and antiangiogenic activity. Cancer Res. 73, 1993–2002 (2013).

44. Haellman, V., Strittmatter, T., Bertschi, A., Stücheli, P. & Fussenegger, M. A versatile plasmid architecture for mammalian synthetic biology (VAMSyB). Metab. Eng. 66, 41–50 (2021).

45. Mátés, L. et al. Molecular evolution of a novel hyperactive Sleeping Beauty transposase enables robust stable gene transfer in vertebrates. Nat. Genet. 41, 753–761 (2009).

46. Ran, F. A. et al. Genome engineering using the CRISPR-Cas9 system. Nat. Protoc. 8, 2281–2308 (2013).

