## Supplementary_Information for "PERK-dependent translational attenuation restrains a ubiquitin-dependent SQSTM1 phosphorylation program that supports tumor stress fitness"

* Correspondence: Mohamedm@ekmd.huji.ac.il


### Supplementary Table S1.

| Plasmid | Description and cloning method | Reference |
| --- | --- | --- |
| pRB-4 | A mammalian expression plasmid containing an rtTA cassette driven by the constitutive EF1α promoter using the Sleeping Beauty-mediated backbone as described in Haellman *et al*.[1]<br>[EF1α–rtTA–bGH poly(A) :: pCMV–ZeoR–P2A– Ruby –poly(A)].<br>EF1α- rtTA coding sequence was purchased from Twist, digested with MluI and SbfI, and ligated into the plasmid using [illegible] DNA ligase. | This work |
| pSH-80 | A mammalian expression plasmid containing a FLAG-tagged Human ATF4 cassette driven by a doxycycline-responsive promoter using Sleeping Beauty-mediated backbone as described in Haellman *et al*.[1]<br>[TetO7–FLAG-ATF4–bGH poly(A) :: pRPBSA–yPet–P2A–PuroR–poly(A)].<br>The TetO7–FLAG-ATF4 sequence was purchased from Twist, digested with MluI and SbfI, and ligated into the plasmid using [illegible] DNA ligase. | This work |
| pSH-101 | A mammalian expression plasmid containing a FLAG-tagged eIF2α (S51A) cassette driven by a doxycycline-responsive promoter was used in the Sleeping Beauty-mediated backbone as described in Haellman *et al*.[1]<br>[TetO7– eIF2α (S51A) -FLAG–bGH poly(A):: pRPBSA–yPet–P2A–PuroR–poly(A)].<br>The TetO7– eIF2α (S51A) -FLAG sequence was purchased from Twist, digested with MluI and SbfI, and ligated into the plasmid using T4 DNA ligase. | This work |
| pSH-102 | A mammalian expression plasmid containing a FLAG-tagged eIF2α (S51D) cassette driven by a doxycycline-responsive promoter was used in the Sleeping Beauty-mediated backbone [illegible] described in Haellman *et al*.[1]<br>[TetO7– eIF2α (S51D) -FLAG–bGH poly(A):: pRPBSA–yPet–P2A–PuroR–poly(A)].<br>The TetO7– eIF2α (S51D) -FLAG sequence was purchased | This work |

| | | |
| --- | --- | --- |
| | from Twist, digested with MluI and SbfI, and ligated into the plasmid using T4 DNA ligase. | |
| pIMI-18 | A mammalian expression plasmid containing a FLAG-tagged SQSTM1 (WT) cassette driven by the constitutive EF1α promoter was used in the Sleeping Beauty-mediated backbone as described in Haellman *et al*.[1]<br>[EF1α –FLAG– SQSTM1 (WT) -bGH poly(A) :: pPGK–PuroR–poly(A)].<br>The FLAG– SQSTM1 (WT) sequence was purchased from Twist, digested with HindIII and SbfI, and ligated into the plasmid using T4 DNA ligase. | This work |
| pIMI-19 | A mammalian expression plasmid containing a FLAG-tagged SQSTM1 (S349D) cassette driven by the constitutive EF1α pro[illegible] was used in the Sleeping Beauty-mediated backbone as descri[illegible] in Haellman *et al*.[1]<br>[EF1α –FLAG– SQSTM1 (S349D) -bGH poly(A) :: pPGK–PuroR–poly(A)]. The FLAG– SQSTM1 (S349D) sequence was purchased [illegible] Twist, digested with HindIII and SbfI, and ligated into the plasm[illegible] using T4 DNA ligase. | This work |
| pIMI-24 | A mammalian expression plasmid containing a FLAG-tagged SQSTM1 (S403D) cassette driven by the constitutive EF1α promoter was used in the Sleeping Beauty-mediated backbone [illegible] described in Haellman *et al*.[1]<br>[EF1α –FLAG– SQSTM1 (S403D) -bGH poly(A) :: pPGK–PuroR–poly(A)].<br>The FLAG– SQSTM1 (S403D) sequence was purchased from Twist, digested with HindIII and SbfI, and ligated into the plasmid using T4 DNA ligase. | This work |
| pIMI-25 | A mammalian expression plasmid containing a FLAG-tagged SQSTM1 (S349D+S403D) cassette driven by the constitutive EF1α promoter was used in the Sleeping Beauty-mediated backbone as described in Haellman *et al*.[1]<br>[EF1α –FLAG– SQSTM1 (S349D+S403D) -bGH poly(A) :: pPGK–PuroR–poly(A)].<br>The FLAG– SQSTM1 (S349D+S403D) sequence was purchased [illegible] Twist, digested with HindIII and SbfI, and ligated into the plasmid using T4 DNA ligase. | This work |
| pSH-132 | A mammalian expression plasmid containing a Sec61b-V5-TurboID cassette driven by the constitutive EF1α promoter was used in the Sleeping Beauty-mediated backbone as described in Haellman *et al*.[1]<br>[EF1α – Sec61b-V5-TurboID -bGH poly(A) :: pPGK–PuroR–poly(A)].<br>The Sec61b-V5-TurboID sequence was adopted from Kim et al. (Addgene plasmid #166971) and purchased from Twist, digeste[illegible] with HindIII and SbfI, and ligated into the | This work |

| | | |
| --- | --- | --- |
| | plasmid using T4 DNA ligase. | |
| pTS395_PhCMV-SB100 | Mammalian expression plasmid encoding the Sleeping Beauty transposase SB100X (Addgene plasmid #169633). | Haellman *et al*. (2021)[1] |
| pSpCas9(BB)-2A-GFP (PX458) | Mammalian expression plasmid encoding *S. pyogenes* Cas9 linked to EGFP via a 2A peptide, together with an sgRNA cloning backbone. | Ran *et al.* (2013)[3] |

### Supplementary Table S2.

Guide oligonucleotides (gRNAs) used to generate knockout human cell lines. Oligonucleotides were cloned into pSpCas9(BB)-2A-GFP (PX458; Addgene plasmid #48138) using BbsI, as described by Ran et al.[3]

| Gene | Forward oligo (5'→3') | Reverse oligo (5'→3') |
| --- | --- | --- |
| PERK | caccgccgaggctcctgctctcccg | aaaccgggagagcaggagcctcggc |
| IRE1α | caccgagaggacaggctcaatcaaa | aaactttgattgagcctgtcctctc |
| ATF6 | caccgctcttcagcggagccactga | aaactcagtggctccgctgaagagc |
| NRF2 | caccggcgacggaaagagtatgagc | aaacgctcatactctttccgtcgcc |
| ATF4 | caccgagatgaccttctgaccacgt | aaacacgtggtcagaaggtcatctc |

**Note:** The CACC and AAAC (red color) sequences provide BbsI-compatible cloning overhangs. The additional 5' G supports transcription from the U6 promoter; the terminal C on each reverse oligo complements this G.

### Supplementary references


1. Haellman, V., Strittmatter, T., Bertschi, A., Stücheli, P. & Fussenegger, M. A versatile plasmid architecture for mammalian synthetic biology (VAMSyB). *Metab. Eng.* **66**, 41–50 (2021).
2. Kim, K.-E. et al. Dynamic tracking and identification of tissue-specific secretory proteins in the circulation of live mice. *Nat. Commun.* **12**, 5204 (2021).
3. Ran, F. A. et al. Genome engineering using the CRISPR-Cas9 system. *Nat. Protoc.* **8**, 2281–2308 (2013).
